# Optimized RNA hydrolysis preserves epitranscriptome fidelity for accurate quantification

**DOI:** 10.64898/2026.12.29.777387

**Authors:** Chi-Kong Chan, Jingjing Sun, Alex Reading, Michael S. DeMott, Peter C. Dedon

## Abstract

The epitranscriptome comprises dozens of RNA modifications in all RNA molecules and is of intense interest in biomedical research and therapeutics. Liquid chromatography-coupled tandem mass spectrometry (LC-MS/MS) is widely used to quantify modified ribonucleosides, yet >20 published RNA hydrolysis protocols introduce significant artifacts and quantitative variation. Here we compared three benchmarked protocols to identify optimal conditions for precise and accurate quantification of 48 modified ribonucleosides on a single platform. Two-thirds of the modifications showed protocol-dependent variation, attributable to chemical instability, nuclease biases, and LC-MS matrix effects. Mitochondrial modifications 5-taurinomethyluridine and 2-thio-5-tauromethyluridine were particularly affected by nuclease choice and pH. We developed a one-step protocol, free of MS-incompatible components, which minimized biases and outperformed established protocols. This work highlights the importance of RNA isolation and processing as major determinants of epitranscriptome fidelity and the need to standardize protocols to preserve quantitative precision and accuracy in RNA modification analyses.

## Introduction

Post-transcriptional RNA modification represents one of the most chemically diverse layers of gene regulation.^1,2^ Approximately 180 structurally distinct modifications – the epitranscriptome – have been identified across all kingdoms of life,^3^ with 70+ modified ribonucleosides reported in the human RNome.^4^ Distributed across all major RNA classes, these modifications regulate RNA structure, processing, and stability, as well as gene expression at the level of translation in cell physiology and environmental adaptation.^1,5–7^ Their installation, removal, and recognition involve a diverse repertoire of writer, eraser, and reader proteins,^8^ and dysregulation of RNA modification machinery has been linked to >100 human diseases, including cancer and neurological, developmental, and metabolic disorders.^2,9–11^ RNA modifications are also increasingly being harnessed to improve the efficacy and safety of RNA therapeutics,^12,13^ as exemplified by the incorporation of N^1^-methylpseudouridine in COVID-19 mRNA vaccines to suppress innate immune responses.^14^ Despite their biological and therapeutic importance, comprehensive profiling of RNA modifications remains analytically challenging because of their structural diversity and, in some cases, instability, the presence of isobaric isomers, and their low and uneven abundance across RNA classes.^15^

Liquid chromatography-coupled tandem mass spectrometry (LC-MS/MS) has emerged as the gold standard for the global detection and quantification of modified ribonucleosides,^15,16^ enabling the analysis of more than 60 modifications in a single run.^17^ The major limit to the scope of LC-MS/MS analyses is the availability of chemical standards for accurate identification and quantification. In a typical workflow, RNA is first hydrolyzed to ribonucleosides through the actions of an endonuclease (e.g., nuclease P1, NP1; nuclease S1; or benzonase, Benz) and a phosphodiesterase (e.g., snake venom phosphodiesterase I, PDE I) to release mono-ribonucleotides and a phosphatase (e.g., calf intestinal alkaline phosphatase, CIAP) to dephosphorylate the ribonucleotides.^18^ The resulting ribonucleosides are then resolved by reversed-phase LC and detected and quantified by MS/MS.

Assuming that high-fidelity RNA isolation and purification methods have been used, the challenge for RNA hydrolysis lies in the complexity of the locations and chemical structures of the dozens of RNA modifications in the RNome. RNA modifications span the range of charge, polarity, and stability to ionic environment, pH, and temperature.^19,20^ Coupling this to the unique chemical environment of the RNA sequence surrounding each modification introduces significant and poorly defined obstacles to the hydrolytic enzymes, which all differ in pH optima, cofactors, and substrate preferences. The hydrolysis conditions can thus influence both the completeness of ribonucleoside release and fidelity of individual modifications. Components of the reaction buffer can further alter LC behavior and MS ionization efficiency for individual ribonucleosides, introducing further bias into relative and absolute quantification. More than 20 RNA hydrolysis protocols have been published (Supplementary Table 1), each differing in buffer composition and pH, enzyme combination, and incubation time. However, the contributions of these variables to protocol-dependent modification profiles remain poorly defined.

As part of the Human RNome Project Consortium, which aims to establish the infrastructure, standards, and protocols necessary for sequencing all human RNAs and mapping their modifications,^21^ we recently conducted the first multi-laboratory comparison of LC-MS/MS-based RNA modification analysis as a step toward harmonization.^18^ This foundational study revealed coefficients of variation (CV) of ∼20% for relative quantification of 24 modifications and ∼10% for absolute quantification of 16. However, the study was not designed to interrogate the mechanisms underlying protocol-dependent differences and therefore could not explain why several modifications, such as dihydrouridine (D) and pseudouridine (Ψ), varied substantially among protocols and laboratories, nor whether such differences extend to the many modifications not analyzed. These unresolved aspects limit the empirical basis for selecting a hydrolysis protocol suited to modifications and RNA classes of interest.

To resolve these many problems and uncertainties, we systematically compared the three established protocols used in the multi-laboratory comparison,^18^ which embraced most of the 21 published protocols, using identical human RNA preparations and a single LC-MS/MS platform to quantify 48 modified ribonucleosides across cellular and mitochondrial RNA. By minimizing variation in operators, instrumentation, chromatographic conditions, and data processing, this design enabled us to assess the contribution of RNA hydrolysis conditions to the measured modification profiles. While the overall profiles were similar, two-thirds of the modifications showed strong protocol-dependent differences of up to 26-fold. We traced these differences to three principal mechanisms: modification stability under the hydrolysis conditions, choice of nuclease, and MS matrix effects. Notably, the taurine-containing mitochondrial tRNA modifications 5-taurinomethyluridine (τm^5^U) and 5-taurinomethyl-2-thiouridine (τm^5^s^2^U), whose loss underlies mitochondrial diseases MELAS and MERRF,^22^ were undetectable or nearly lost in the absence of NP1 and, for τm^5^s^2^U, under alkaline pH. Guided by these findings, we developed a single-step optimized hydrolysis (OPT) protocol performed under mildly acidic conditions without MS-incompatible components. The OPT protocol minimized conversion artifacts, improved the release of hypermodified ribonucleosides, including taurine modifications, and outperformed the established protocols for most modifications. Together, this work identifies RNA hydrolysis as a major, underappreciated source of bias in modification profiling and provides mechanistically informed design principles and a validated protocol toward standardization.

## Results

We first surveyed the literature for RNA hydrolysis protocols used in LC-MS/MS-based modification analysis and identified 21 representative protocols from four major families (Supplementary Table 1): (A) two-step protocols comprising acidic nuclease digestion followed by dephosphorylation at neutral to alkaline pH (10 protocols); and one-pot protocols performed at (B) alkaline pH (6 protocols), (C) acidic pH (2 protocols), or (D) neutral pH (3 protocols). Protocols varied substantially in buffer composition, enzyme combinations and amounts, inclusion of deaminase inhibitors and antioxidants, and incubation time. We selected the protocols used in the published multi-laboratory comparison of LC-MS/MS-based RNA modification analysis^18^ (i.e., Brown, JGU, and MIT protocols) because they represent the two most common families (A and B), collectively span major differences in hydrolysis conditions, and have substantial comparative data for 24 modifications. We first compared these protocols across 48 modifications (Fig. 1), investigated the mechanisms underlying protocol-dependent differences (Fig. 2), and then built on these insights to develop and validate the OPT protocol (Figs. 3, 4).

**Fig. 1.**
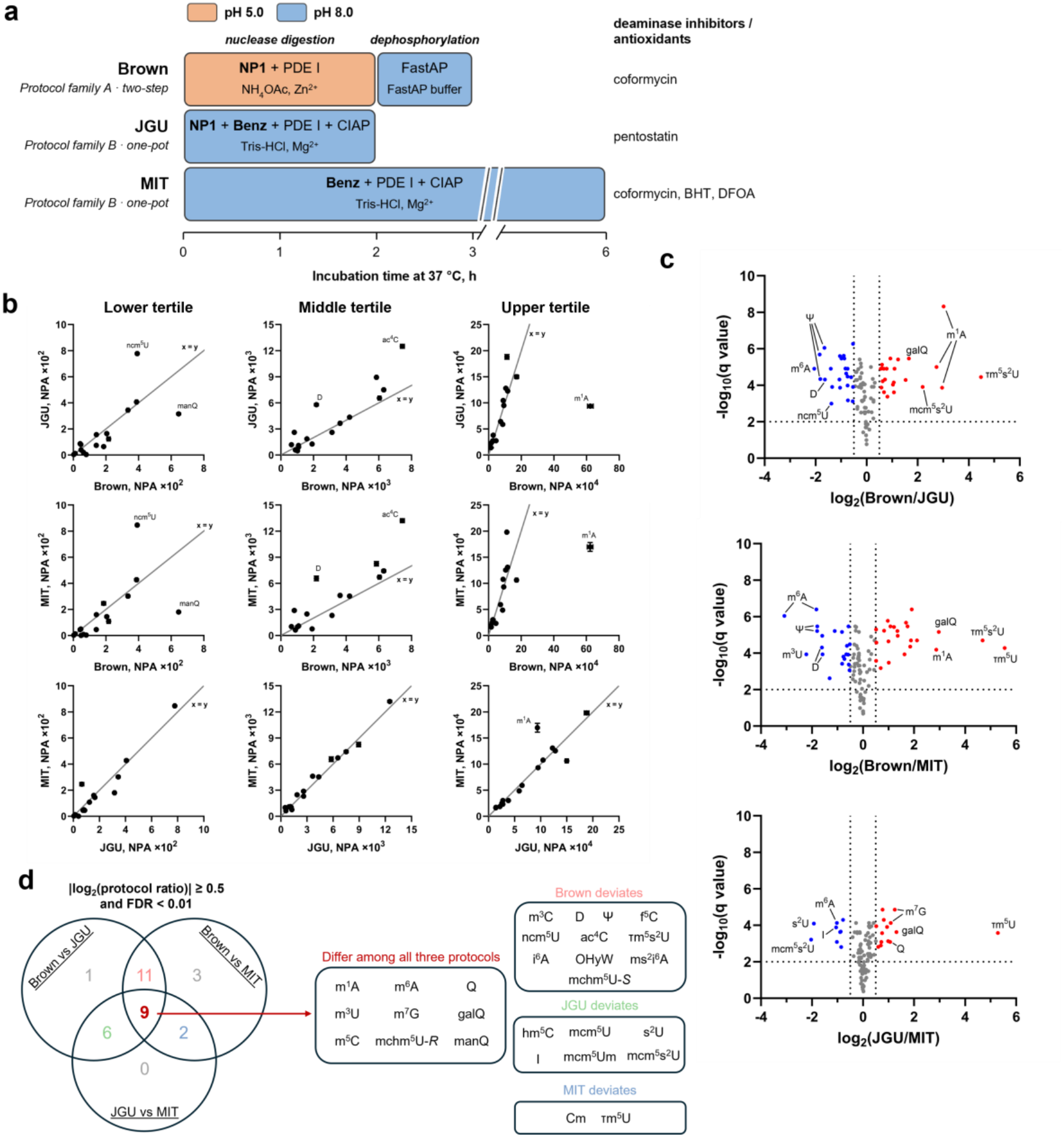
Established hydrolysis protocols yield similar overall profiles but diverge for two-thirds of modifications. **a**, Details of the Brown, JGU, and MIT hydrolysis protocols. **b**, Pairwise comparison of NPA between protocols within the lower, middle and upper NPA tertiles (n=16 modifications each; **Supplementary Table 2**). Each point represents one modification; data are mean ± s.d. of 3 independent hydrolysis reactions. Agreement statistics are given in **Supplementary Table 3**. **c**, Volcano plots comparing NPA for each modification between pairs of protocols. Each point represents one modification in one RNA preparation. Red and blue indicate modifications significantly higher or lower, respectively, in the first-named protocol (|log₂(protocol ratio)| ≥ 0.5 and false discovery rate (FDR) < 0.01; dotted lines); grey indicates no significant difference. q values were obtained from two-sided unpaired t-tests with Welch’s correction and corrected for multiple comparisons within each protocol pair by the two-stage step-up procedure of Benjamini, Krieger and Yekutieli; n = 3 independent hydrolysis reactions per protocol. Values below the limit of detection were assigned a log₂(NPA) of 0 (NPA = 1); this applied only to τm^5^U in MIT hydrolysates (**Online Methods**). **d**, Venn diagram of the 32 modifications that differed significantly in at least one pairwise comparison in at least one RNA preparation. Boxes list modifications that differed in all three comparisons and those for which one protocol deviated from the other two. Modifications that differed in only one comparison are not listed (acp^3^U, m^2^G, m^5^Cm and m^5^Um).

**Fig. 2.**
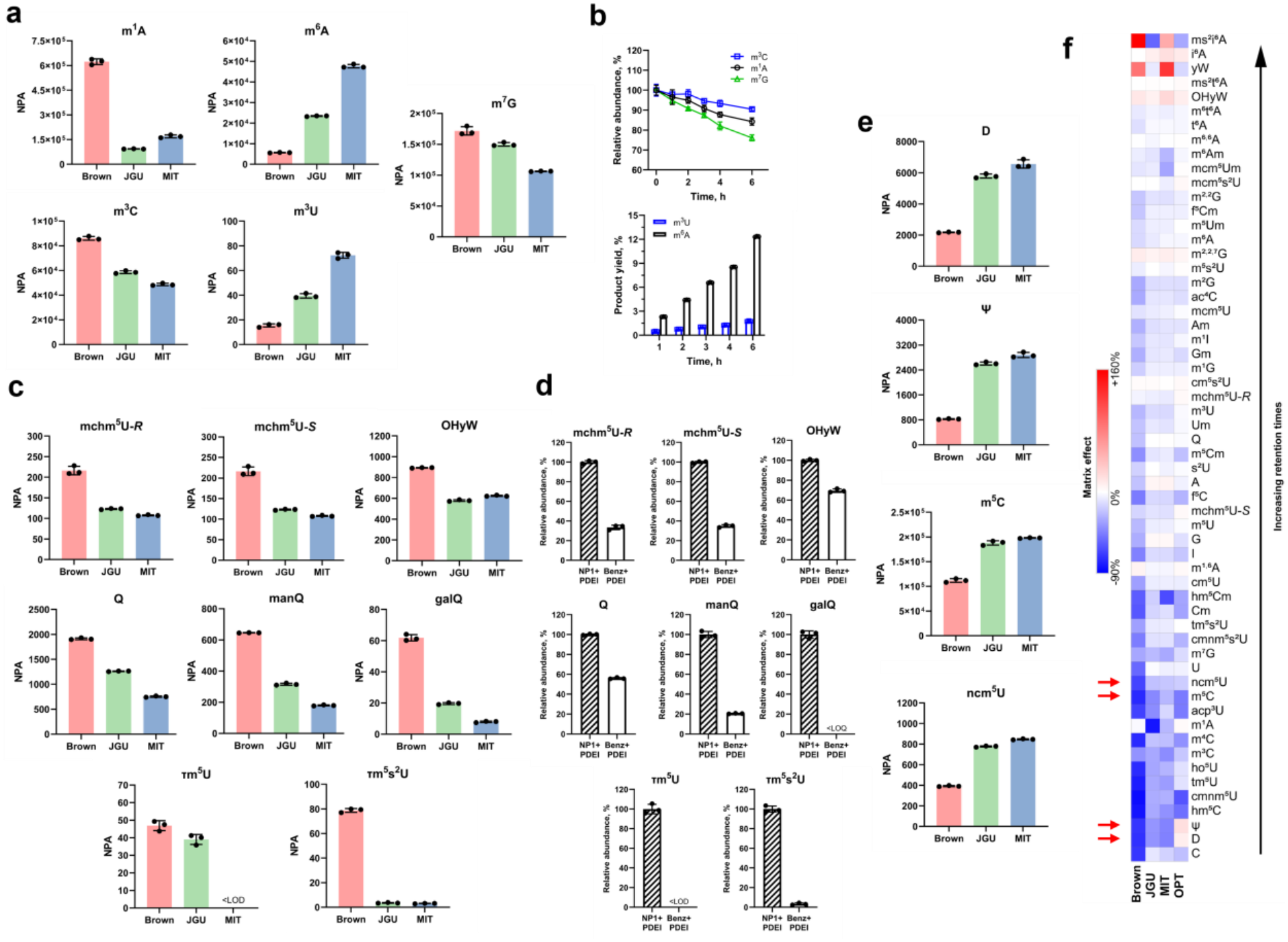
Three mechanisms underlie protocol-dependent differences in modification levels. **a**, NPA of modifications sensitive to pH and incubation time (m1A, m6A, m7G, m3C, m3U) in cellular small RNA hydrolysates obtained with the Brown, JGU and MIT protocols. **b**, Stability of m3C, m1A, and m7G in enzyme-free MIT buffer (pH 8.0) at 37 °C (top), shown as the percentage remaining relative to 0 h. Bottom: formation of m6A and m3U from m1A and m3C, respectively, shown as yield relative to the initial molar amount of the precursor. **c**, NPA of modifications whose release depends on nuclease choice in hydrolysates obtained using the three protocols. mchm5U-*R*, mchm5U-*S*, OHyW, Q, manQ, and galQ were measured in cellular small RNA hydrolysates, whereas τm5U and τm5s2U were measured in mitochondrial small RNA hydrolysates. **d**, Relative abundance of the modifications shown in **c** following digestion of the corresponding RNA preparations with NP1 + PDE I (OPT protocol) or Benz + PDE I (MIT protocol), normalized to the values obtained with NP1 + PDE I. **e**, NPA of modifications affected by the reaction matrix (D, Ψ, m5C and ncm5U) in cellular small RNA hydrolysates obtained with the three protocols. **f**, Matrix effects (ME) of the enzyme-free Brown, JGU, MIT and OPT reaction buffers on the ionization of modified and canonical ribonucleosides, ordered by retention time. ME for each ribonucleoside in each buffer was calculated as ME (%) = [(slope in buffer / slope in water) − 1] × 100 (**Online Methods**), with negative and positive values indicating ion suppression and enhancement, respectively. Red arrows mark the modifications shown in **e**. In **a**–**e**, data are mean ± s.d. of 3 independent reactions; points show individual values. <LOD, below the limit of detection; <LOQ, below the limit of quantification.

**Fig. 3.**
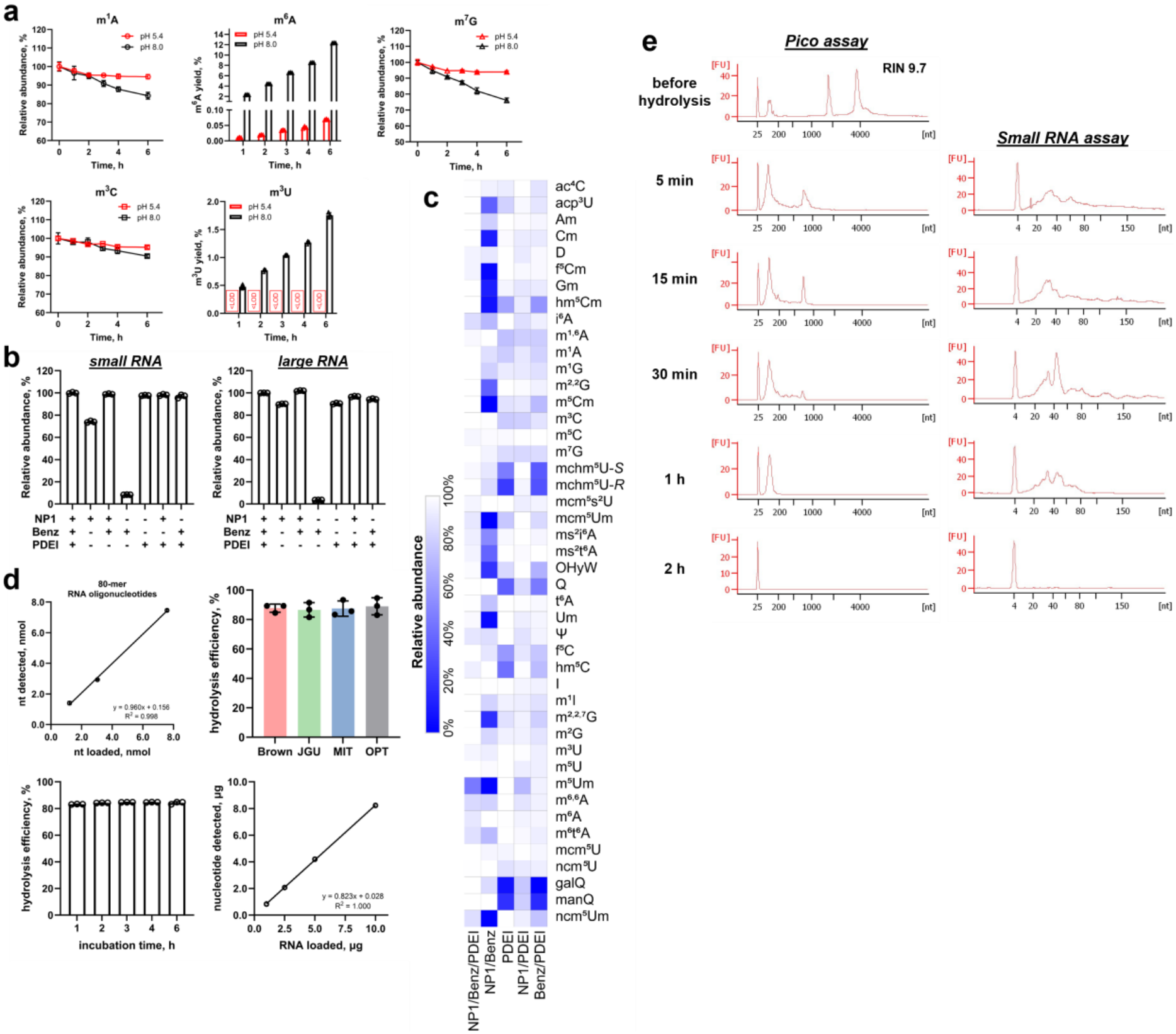
Design and validation of the optimized hydrolysis (OPT) protocol. **a**, Stability of m^1^A, m^7^G, and m^3^C and formation of m^6^A and m^3^U during incubation at 37 °C in enzyme-free OPT (pH 5.4) and MIT (pH 8.0) buffers. Stability is shown as the percentage remaining relative to 0 h; m^6^A and m^3^U are shown as yields relative to the initial molar amount of the precursors. <LOD, below the limit of detection. **b**, Release of canonical ribonucleosides from cellular small and large RNA hydrolyzed with the indicated combinations of NP1, Benz, and PDE I in OPT buffer (pH 5.4). Values are expressed as percentages of the highest value obtained across all enzyme combinations. **c**, Relative abundance of modified ribonucleosides in cellular small and large RNA hydrolyzed with the indicated enzyme combinations, normalized to the combination yielding the highest NPA for each modification. **d**, Hydrolysis efficiency. Top left: nucleotides detected versus loaded for a synthetic 80-mer RNA oligonucleotide hydrolyzed with the OPT protocol. Top right: hydrolysis efficiency of cellular total RNA with the Brown, JGU, MIT and OPT protocols. Bottom left: hydrolysis efficiency of the OPT protocol after 1–6 h of incubation. Bottom right: ribonucleosides detected versus amount of cellular total RNA loaded. Lines show linear regression fits. Hydrolysis efficiency was calculated as described in **Online Methods**. **e**, Bioanalyzer electropherograms of total cellular RNA before and during hydrolysis with the OPT protocol (5 min to 2 h), analyzed with the RNA 6000 Pico (left) and Small RNA (right) assays. In **a**, **b**, and **d**, data are mean ± s.d. of 3 independent reactions; points show individual values.

### Two-thirds of modifications vary for established RNA hydrolysis protocols

We applied the Brown, JGU, and MIT protocols (Fig. 1a) to identical HEK293T cellular large RNA, small RNA, and mitochondrial small RNA preparations of high quality (Bioanalyzer tracings in Extended Data Fig. 1a) and analyzed all hydrolysates on a single LC-MS/MS platform for 48 modified ribonucleosides for which chemical standards were available (Extended Data Fig. 1b). Mitochondrial RNA enrichment was confirmed by markedly higher levels of the mitochondrial tRNA-specific modifications s^2^U, τm^5^U, τm^5^s^2^U, f^5^C, and ms^2^i^6^A in mitochondrial small RNA compared to total cellular small RNA (Extended Data Fig. 1c).^10^ m^1,6^A, previously reported in cytoplasmic tRNA,^23^ showed a similar degree of enrichment (Extended Data Fig. 1d), although its presence and transcriptomic location in mitochondrial tRNA require further confirmation. We assessed agreement between protocols using normalized peak areas (NPA), both across all 48 modifications and within lower, middle, and upper NPA tertiles (n = 16 each; Supplementary Table 2). Agreement was evaluated using Lin’s concordance correlation coefficient (CCC), Deming regression, and Bland–Altman analysis (Fig. 1b, Supplementary Table 3, Online Methods).

The JGU and MIT protocols showed high overall agreement (CCC = 0.96; Deming slope = 1.06), whereas the Brown protocol showed substantially lower agreement with both (CCC = 0.46 and 0.59, respectively; Supplementary Table 3). This inconsistency was largely driven by m^1^A, which was 6.6- and 3.7-fold higher in Brown hydrolysates than in JGU and MIT hydrolysates, respectively; excluding m^1^A increased the CCCs to 0.95 and 0.91, respectively. Because m^1^A undergoes Dimroth rearrangement to m^6^A under alkaline conditions,^24^ the higher levels of m^1^A in Brown hydrolysates initially appeared consistent with the shorter exposure to alkaline conditions: 1 h during dephosphorylation, compared with 2 h and 6 h for the JGU and MIT protocols, respectively. However, m^1^A levels were 1.8-fold higher in MIT hydrolysates than in JGU hydrolysates despite the longer incubation at pH 8.0. m^1^A also contributed to most of the residual disagreement between the two protocols in the upper tertile, where its exclusion increased the CCC from 0.92 to 0.97. Together, these observations suggest that incubation time alone does not explain the differences in m^1^A recovery, prompting us to examine additional factors below.

High overall concordance, however, can coexist with substantial differences in individual modifications. Bland–Altman analysis revealed that these differences occurred in both directions, rather than reflecting a consistent tendency for one protocol to yield higher or lower values. Opposing differences largely offset one another, resulting in small, non-significant mean biases whose 95% confidence intervals (CI) included zero in most comparisons. For example, in the lower tertile of the Brown–JGU comparison, manQ and ncm^5^U were approximately two-fold higher and lower, respectively, in Brown than in JGU hydrolysates, yielding no significant mean bias despite wide limits of agreement (LoA; −114 to 158%). The only exception was the lower tertile of the Brown–MIT comparison, in which Brown hydrolysates yielded values that were 47% higher on average than those in MIT hydrolysates (95% CI 3–90%).

The magnitude of disagreement also depended on the protocol pair. Between the JGU and MIT protocols, the LoA narrowed with increasing NPA, from −96 to 157% in the lower tertile to −25 to 34% in the upper tertile after excluding m^1^A, consistent with analytical precision limiting agreement at low signal intensities.^25^ By contrast, comparisons involving the Brown protocol retained wide LoA even in the upper tertile excluding m^1^A (−59 to 51% and −66 to 66% relative to the JGU and MIT protocols, respectively). This is consistent with the substantial differences in its reaction conditions compared to the other two protocols. This divergence was also evident in the middle tertiles, where Deming regression yielded slopes of 1.58 and 1.63 for the JGU and MIT protocols, respectively, relative to the Brown protocol, with both 95% CI excluding 1. Notable examples included D, which was 3.0-fold higher in MIT hydrolysates than Brown, and ac^4^C, which was 1.8-fold higher in JGU hydrolysates than Brown. Thus, despite generally small mean biases, the measured level of an individual modification can differ by up to 6.6-fold depending on the protocol used.

Although these analyses summarize agreement across modifications, they do not establish which individual modifications differ significantly. We therefore compared NPA values for each modification among protocols in each of the three RNA preparations, testing for statistical significance based on three independent hydrolysis reactions per protocol (Fig. 1c). Of the 48 modifications, 32 differed significantly (|log₂(protocol ratio)| ≥ 0.5, false discovery rate (FDR) < 0.01) in at least one pair-wise comparison in at least one RNA preparation (Fig. 1d). Nine differed among all three protocols, including m^1^A, m^6^A, m^3^U, m^5^C, m^7^G, mchm^5^U-*R*, Q, and its glycosylated derivatives galQ and manQ. For another 19 modifications, one protocol deviated from the other two: the Brown protocol for 11 (m^3^C, D, Ψ, f^5^C, ncm^5^U, ac^4^C, τm^5^s^2^U, i^6^A, OHyW, mchm^5^U-*S*, and ms^2^i^6^A), the JGU protocol for 6 (hm^5^C, mcm^5^U, s^2^U, inosine (I), mcm^5^Um, and mcm^5^s^2^U), and the MIT protocol for 2 (Cm and τm^5^U). The remaining 4 (acp^3^U, m^2^G, m^5^Cm, and m^5^Um) differed in only one pairwise comparison.

Notably, D, ac^4^C and Ψ, all of which deviated in Brown hydrolysates, also exhibited poor reproducibility in our previous multi-laboratory study,^18^ suggesting that differences in hydrolysis conditions may have contributed to that variability. The largest differences involved taurine-containing mitochondrial tRNA modifications τm^5^U and τm^5^s^2^U. τm^5^U was readily detected in Brown and JGU hydrolysates but was undetectable in MIT hydrolysates, the only protocol lacking NP1, suggesting that NP1 is necessary for its release. τm^5^s^2^U was 22- and 26-fold higher in Brown hydrolysates than in JGU and MIT hydrolysates, respectively. Although the JGU protocol also includes NP1, its reaction pH (8.0) is well above the optimum for NP1 (∼pH 5), and its reaction buffer lacks Zn^2+^, both of which may limit NP1 activity. Moreover, in cellular small RNA, m^1^A levels were higher and m^6^A level lower in Brown hydrolysates than in JGU and MIT hydrolysates, consistent with the Dimroth rearrangement proposed above.

Because NPA values reflect both the amount of each ribonucleoside released during hydrolysis and buffer-dependent effects on its ionization, these differences could arise from modification instability, incomplete enzymatic release, or matrix effects. Based on their reported chemical properties and the patterns in Fig. 1, we provisionally grouped the affected modifications according to three potential sources of bias: sensitivity to pH and incubation time, dependence on nuclease choice, and susceptibility to matrix effects.

### Alkaline pH, nuclease, and reaction matrix account for protocol-dependent differences

To identify the sources of these protocol-dependent differences, we examined representative modifications from each of the three groups (Fig. 2; results for all modifications are provided in Extended Data Fig. 2a). Group 1 comprised modifications whose levels varied with the duration of alkaline exposure in each protocol: 6 hours at pH 8.0 for the MIT protocol, 2 hours at pH 8.0 for the JGU protocol, and a 1-hour dephosphorylation step in FastAP buffer (nominally pH 8.0) for the Brown protocol. In cellular small RNA, m^1^A, m^3^C, and m^7^G decreased, whereas m^6^A and m^3^U increased, with longer alkaline exposure (Fig. 2a); the lower m^1^A levels in JGU than in MIT hydrolysates were further caused by matrix effects, as described below. Incubation of ribonucleoside standards in enzyme-free MIT buffer (pH 8.0) at 37 ℃ confirmed the underlying chemistry (Fig. 2b). Over 6 hours, m^1^A declined to 84% with concomitant formation of m^6^A (12% yield), consistent with Dimroth rearrangement;^24^ m^3^C declined to 90% with formation of m^3^U (1.7% yield), consistent with deamination;^19^ and m^7^G declined to 76%, consistent with alkaline opening of the imidazole ring.^26^ Inclusion of enzymes did not alter these trends (Extended Data Fig. 2b), indicating that the losses were chemical. The increases in m^6^A and m^3^U were more pronounced in cellular small RNA than in cellular large RNA (Extended Data Fig. 2c), as small RNA (≥ 85% tRNA) is enriched in the precursors m^1^A and m^3^C, providing more substrate for conversion, whereas the higher endogenous levels of m^6^A and m^3^U in large RNA reduce the relative contribution of the conversion product.

Group 2 comprised hypermodified ribonucleosides, including mchm^5^U-*R*, mchm^5^U-*S*, OHyW, Q, manQ, galQ, τm^5^U, and τm^5^s^2^U, all of which were highest with the Brown protocol, the only protocol relying solely on NP1, and lower with the JGU and MIT protocols, both of which contain Benz (Fig. 2c). To test whether this reflected nuclease specificity, we compared their release by NP1 or Benz, each combined with PDE I and CIAP (Fig. 2d). Relative to NP1, Benz released only 20–70% of mchm^5^U-*R*, mchm^5^U-*S*, OHyW, Q, and manQ, and almost none of the remaining modifications: galQ was below the LOQ, τm^5^s^2^U was reduced to ∼3%, and τm^5^U was undetectable. Reduced release of Q by Benz has been reported previously,^19^ but to our knowledge, nuclease dependence has not been demonstrated for τm^5^U, τm^5^s^2^U, galQ, manQ, mchm^5^U, or OHyW. Notably, our results identify a previously unrecognized requirement for NP1 in the efficient release of the taurine-containing modifications. Because the MIT protocol, which uses Benz at its optimal pH, also yielded low levels of these modifications, their poor release reflects an intrinsic limitation of Benz rather than suboptimal reaction conditions. The JGU protocol, which combines NP1 and Benz at pH 8.0 without added Zn²⁺, recovered part of τm^5^U but only trace amounts of τm^5^s^2^U, suggesting that efficient release of taurine-containing modifications requires optimal NP1 activity under acidic pH and Zn²⁺ supplementation.

Group 3 comprised early-eluting modifications, including D, Ψ, m^5^C, and ncm^5^U, whose levels were 1.7– 3.5-fold lower in the Brown protocol than in the JGU and MIT protocols (Fig. 2e). Comparing the slopes of the calibration curves prepared in each enzyme-free reaction buffer with those in water revealed that the Brown buffer suppressed the ionization of these modifications by 66–75%, compared with 20–44% in the JGU and MIT buffers. Across all 58 ribonucleoside standards (54 modified and 4 canonical), ion suppression was most pronounced for early-eluting ribonucleosides, whereas the late-eluting ms^2^i^6^A and yW showed buffer-specific signal enhancement (Fig. 2f). The strong ion suppression in the Brown buffer likely arises from the non-volatile, MS-incompatible components introduced by the dephosphorylation buffer (KCl and Triton X-100 at final concentrations of 60 mM and 0.012%, respectively), which co-elute with these modifications near the column void volume. After correction for matrix effects (see below), the differences in D and Ψ levels narrowed to 1.2–1.8-fold, and those in ncm^5^U levels were eliminated, indicating that matrix-induced suppression largely accounted for their lower levels measured in Brown hydrolysates and may also explain why D was undetectable in one dataset generated with the Brown protocol in our previous multi-laboratory study.^18^ The differences in m^2^G and f^5^C levels similarly diminished after correction (Extended Data Fig. 2d).

Matrix correction also revealed previously masked patterns characteristic of Groups 1 and 2 in certain modifications. For m^1^A, the JGU buffer strongly suppressed its signal (−82%, compared with −25% and −2% in MIT and Brown buffers, respectively), likely due to the co-elution with a high concentration of pentostatin, the deaminase inhibitor used in the JGU protocol (Extended Data Fig. 2e). After correction, m^1^A levels followed the order Brown>JGU>MIT, consistent with increasing duration of alkaline exposure. Similarly, m^5^C, Cm, and hm^5^C levels became the highest in Brown hydrolysates after correction (see below and Extended Data Fig. 2d), following the Group 1 pattern and possibly reflecting deamination of m^5^C and Cm during alkaline hydrolysis, as reported previously;^19^ hm^5^C has not been reported but carrying m^5^C moiety. For Group 2, strong suppression of τm^5^U in the Brown buffer (−80%) masked the difference between protocols. After correction, τm^5^U was 4.1-fold, rather than 1.2-fold, higher in the Brown than in the JGU hydrolysates (see below), reiterating the importance of optimal NP1 activity for the release of taurine-containing modifications. Likewise for acp^3^U, its levels became the highest in the Brown hydrolysates after correction (Extended Data Fig. 2d), corroborating previous reports of higher acp^3^U release by NP1.^19^

Together, these results yield three practical principles for RNA hydrolysis and the subsequent LC-MS/MS analysis. First, alkaline conditions and prolonged incubation should be avoided, because they convert labile modifications in a time-dependent manner. Second, NP1 should be included, because Benz releases several hypermodified ribonucleosides inefficiently and fails to release taurine-containing modifications. Third, the hydrolysis buffer should contain as few MS-incompatible components as possible since non-volatile salts and detergents suppress the ionization of early-eluting modifications. Because no single set of conditions is ideal for every modification, we developed an optimized protocol that balances these requirements while minimizing artifacts.

### A single-step, mildly acidic protocol minimizes hydrolysis artifacts

Of the three established protocols, the Brown protocol best preserved alkali-labile modifications (Fig. 2a). In this protocol, hydrolysis is performed at pH 5.0 in 25 mM NH₄OAc, followed by dephosphorylation in 1x FastAP buffer (nominally pH 8.0). However, the resulting reaction contains ∼22 mM NH₄OAc and only 9 mM Tris-HCl, and the measured pH of a scaled-up mock reaction was ∼6.5 ± 0.2 (Online Methods). These results indicate that the Brown protocol remains mildly acidic throughout, while supporting efficient dephosphorylation. We therefore asked whether a separate pH-adjustment step was necessary for alkaline phosphatase activity. We reasoned that hydrolysis and dephosphorylation could be combined in a single mildly acidic buffer, avoiding both alkaline exposure and the MS-incompatible components in the FastAP buffer. Because optimal NP1 activity was required for efficient release of several hypermodified ribonucleosides (Fig. 2c), we selected a reaction pH of 5.4 to better accommodate PDE I and CIAP activity while remaining close to the reported pH optimum for NP1.

We first compared the stability of Group 1 modifications at pH 5.4 and pH 8.0 over 6 h (Fig. 3a). After 6 h, 95%, 95%, and 94% of m^1^A, m^3^C, and m^7^G, respectively, remained intact at pH 5.4, compared with 84%, 90%, and 76% at pH 8.0. Formation of m^6^A and m^3^U decreased from 12% and 1.7% at pH 8.0 to 0.07% and below the LOD, respectively, at pH 5.4, demonstrating that mildly acidic conditions largely prevent these conversions. Of the other modifications tested (Extended Data Fig. 3), m^1,6^A, m^5^C, and m^5^Cm were stable under both conditions, whereas m^2,2,7^G and mcm^5^s^2^U were slightly more stable at pH 5.4. The greater stability of m^2,2,7^G under mildly acidic conditions is consistent with its m^7^G moiety being susceptible to alkaline ring opening. Conversely, yW and OHyW were slightly more stable at pH 8.0, consistent with the known acid lability of yW derivatives,^27^ although losses of both remained below 10% within the 2-h incubation at pH 5.4. Inclusion of the hydrolysis enzymes did not substantially alter stability under either condition (Extended Data Fig. 3). Thus, mildly acidic conditions better preserve most of the modifications tested and reduce conversion artifacts than the alkaline conditions used in conventional protocols.

Because Benz, PDE I, and alkaline phosphatase are typically used at pH 8.0,^18^ performing RNA hydrolysis at pH 5.4 departs from convention, and we therefore tested whether they retain sufficient activity at pH 5.4. Apart from the reaction pH, we adopted the buffer components and enzymes, their respective amounts, and the incubation time from the established protocols. We hydrolyzed cellular small and large RNA using all combinations of NP1, Benz, and PDE I in the presence of CIAP and quantified the released canonical ribonucleosides (Fig. 3b). Neither endonuclease alone achieved near-complete hydrolysis, consistent with their known intrinsic limitations. NP1 alone released 74% and 90% of the canonical ribonucleosides from small and large RNA, respectively, whereas Benz alone released <10%. The poor performance of Benz alone cannot be attributed to the suboptimal acidic pH, as Benz requires PDE I for complete hydrolysis even at pH 8.0.^19^ In contrast, PDE I alone released ≥90% of the canonical ribonucleosides, indicating that it can perform extensive hydrolysis even at pH 5.4. All other combinations containing two or more nucleases released > 94%, supporting efficient hydrolysis and dephosphorylation at mildly acidic conditions. Notably, NP1 and Benz together released ≥99% of the canonical ribonucleosides without PDE I, suggesting complementary activities of the two endonucleases. One possible explanation is that Benz cleaves regions that are poorly accessible to NP1, allowing NP1 to convert the resulting fragments into mononucleotides.

However, complete release of canonical ribonucleosides does not guarantee complete release of all modifications. We therefore compared the release of individual modifications across enzyme combinations (Fig. 3c). NP1 alone and Benz alone were excluded, because their incomplete hydrolysis of canonical ribonucleosides would bias NPA-based comparisons. Omission of PDE I markedly impaired the release of 2′-O-methylated ribonucleosides, with Cm, Gm, Um, m^5^Um, m^5^Cm, f^5^Cm, hm^5^Cm, mcm^5^Um, and ncm^5^Um reduced to 0–12% with NP1 and Benz, consistent with their limited ability to cleave at sites containing 2′-O-methylated residues.^19^ Conversely, omission of NP1 impaired the release of Q and its derivatives as well as mchm^5^U. With PDE I alone or with Benz and PDE I, the release of galQ, manQ, mchm^5^U-*R*, mchm^5^U-*S*, and Q fell to 0–49%, and the similar profiles of these two combinations indicated that Benz contributed little to their release. Together with the requirement for NP1 to release τm^5^U and τm^5^s^2^U (Fig. 2d), these results establish NP1 as indispensable for hypermodified ribonucleosides that Benz fails to release. NP1 combined with PDE I released all modifications most consistently, averaging 92.7 ± 6.6% of the maximum across modifications and with none below 72%, comparable to the three-enzyme combination (95.9 ± 8.6%), although release of Q and its derivatives was slightly lower without Benz. Because the three-enzyme combination released m^5^Um poorly (47%), no combination was optimal for every modification. We therefore selected NP1 and PDE I as the minimal enzyme set, which provided the most uniform release across modifications.

The remaining components of the OPT buffer were chosen to support enzyme activity while minimizing the artifacts identified above and reported previously. Because NP1 is Zn^2+^-dependent and PDE I and CIAP require Mg^2+^, the buffer was supplemented with both ZnCl_2_ and MgCl_2_ and omitted deferoxamine (DFOA), the metal chelator used in the MIT protocol, to avoid sequestering Zn²⁺. Combining hydrolysis and dephosphorylation in a single NH_4_OAc buffer eliminated the use of FastAP buffer, therefore excluding the KCl and Triton X-100 introduced in the Brown protocol. Furthermore, coformycin was included to prevent adenosine deamination, BHT to limit oxidation, and ^15^N_5_-dA as an internal standard to monitor instrument performance. The resulting OPT reaction buffer comprises NP1, PDE I, and CIAP in NH_4_OAc buffer (pH 5.4) supplemented with ZnCl_2_, MgCl_2_, BHT, and coformycin (Online Methods). Consistent with the absence of MS-incompatible components, the OPT buffer caused less ion suppression for most early-eluting modifications than the Brown buffer (Fig. 2f).

We next validated the OPT protocol using an unmodified 80-nt RNA oligonucleotide of defined sequence, for which the expected nucleotide composition can be calculated exactly. The OPT protocol recovered 96% of the input nucleotides (slope = 0.96, R^2^ = 0.998; Fig. 3d), indicating close agreement between the measured and expected amounts following hydrolysis and canonical ribonucleoside quantification. Because this unmodified oligonucleotide does not capture the complexity of cellular RNA, we also evaluated hydrolysis efficiency using total cellular RNA. The OPT protocol yielded an apparent recovery of 87%, comparable to the Brown, JGU, and MIT protocols (87–89%). Unlike the defined oligonucleotide, total cellular RNA lacks an accurately known molar input: the amounts hydrolyzed and injected were estimated from absorbance at 260 nm using a generic conversion factor, because the nucleotide composition required for a sequence-specific extinction coefficient was unknown. The lower apparent recovery may therefore reflect uncertainty in this input estimate, the exclusion of modified ribonucleosides from the calculation, or incomplete hydrolysis, which cannot be distinguished by canonical quantification alone. Canonical recovery increased linearly with RNA input from 1 to 10 µg (R^2^ = 1.00), indicating that the enzyme amounts were sufficient for this range. Similar recovery was observed between 1 and 6 h of incubation, suggesting that canonical release was complete within 1 h (Fig. 3d).

Because canonical recovery is insensitive to small amounts of incompletely digested RNA and unable to distinguish incomplete hydrolysis from the other factors described above, we monitored the progress of hydrolysis by analyzing residual RNA fragments (Fig. 3e). The Pico Chip Bioanalyzer assay showed that fragmentation of intact RNA within 5 min, although a distinct peak <200 nt remained visible at 1 h. The Small RNA Chip Bioanalyzer assay, which resolves shorter species, revealed fragments of 6–150 nt that progressively decreased in size over time but remained detectable at 1 h, despite the apparent plateau in canonical recovery. These persistent fragments may correspond to more extensively modified or highly structured regions that are hydrolyzed more slowly, raising the possibility that a 1-hour incubation underestimates modified ribonucleoside abundance. No residual fragments were observed after 2 hours in either assay, although oligonucleotides shorter than 6 nt could not be assessed.^28^ We therefore retained a 2-hour incubation for the OPT protocol, which allowed extensive hydrolysis, as demonstrated by canonical recovery and the absence of detectable RNA fragments, while limiting prolonged exposure of acid-labile modifications.

### Benchmarking the OPT protocol against established protocols

Having established the reaction components and incubation time of the OPT protocol, we compared its performance with that of the three established protocols using the same cellular small RNA, cellular large RNA, and mitochondrial small RNA preparations. To account for differences in matrix effects among the four reaction buffers (Fig. 2f), NPA values were corrected for buffer-specific ion suppression or enhancement, allowing comparison of ribonucleoside release rather than differences in ionization. These corrections could not be applied to galQ, manQ, and ncm^5^Um because their synthetic standards were not available. We evaluated the same 48 modifications using the agreement analyses as presented in Fig. 1 (Fig. 4a and Supplementary Table 4).

**Fig. 4.**
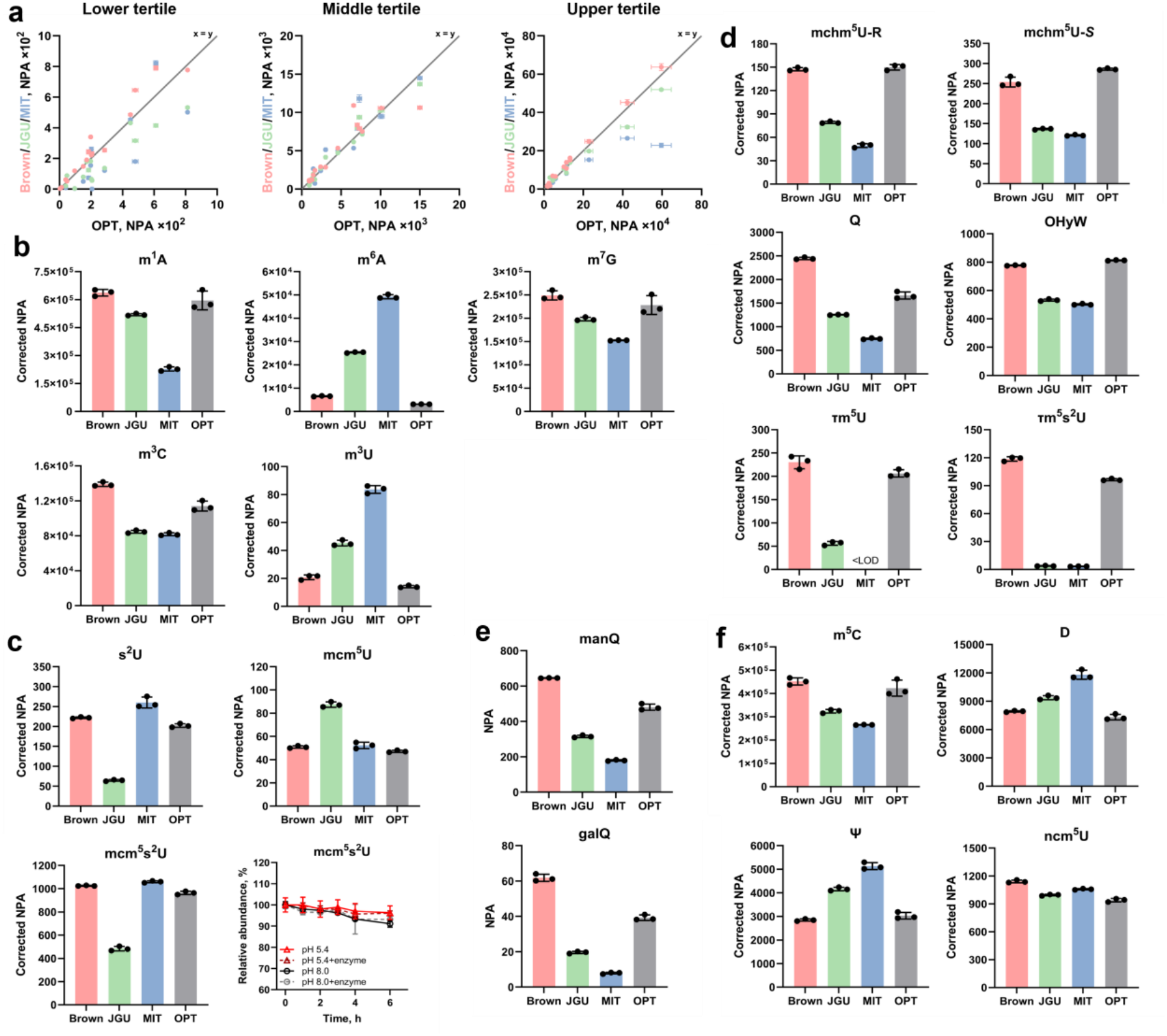
Benchmarking of the OPT protocol against the established protocols. **a**, Pairwise comparison of matrix-corrected NPA between the OPT protocol (x axis) and the Brown, JGU and MIT protocols (y axis; red, green and blue, respectively) within the lower, middle and upper tertiles (n = 16 modifications each; **Supplementary Table 5**). Each point represents one modification; data are mean ± s.d.. **b**, Matrix-corrected NPA of modifications sensitive to pH and incubation time (m^1^A, m^6^A, m^7^G, m^3^C and m^3^U) in cellular small RNA hydrolysates obtained with the Brown, JGU, MIT, and OPT protocols. **c**, Matrix-corrected NPA of the thiolated uridines s^2^U, mcm^5^U, and mcm^5^s^2^U. Bottom right: stability of mcm^5^s^2^U during incubation at 37 °C in OPT (pH 5.4) and MIT buffers (pH 8.0) with or without enzymes, shown as the percentage remaining relative to 0 h. **d**, Matrix-corrected NPA of modifications whose release depends on the nuclease (mchm^5^U-*R*, mchm^5^U-*S*, Q, OHyW, τm^5^U, and τm^5^s^2^U). **e**, Uncorrected NPA of manQ and galQ, for which matrix effects could not be determined due to the lack of synthetic standards. **f**, Matrix-corrected NPA of modifications affected by the reaction matrix (m^5^C, D, Ψ and ncm^5^U). Matrix-corrected NPA = NPA/(1 + ME/100), where ME is the matrix effect (%) of the corresponding enzyme-free reaction buffer (Fig. 2f and **Online Methods**). RNA preparations are listed for each modification in **Supplementary Table 5**. Data are mean ± s.d. of 3 independent hydrolysis reactions; points show individual values. <LOD, below the limit of detection.

The OPT protocol agreed most closely with the Brown protocol (CCC = 1.00, 95% CI 0.99–1.00), consistent with their shared nucleases and mildly acidic conditions, although OPT yielded slightly lower values on average (bias = −9%, 95% CI −15 to −3%; Deming slope = 1.08). Agreement was lower with the JGU protocol (CCC = 0.98) and lowest with the MIT protocol (CCC = 0.78), with OPT yielding systematically higher values than both (bias = +14% and +23%; Deming slope = 0.85 and 0.53, respectively). The LoA were narrowest for the comparison with the Brown protocol (−49 to 31%), compared with −71 to 99% and −84 to 129% for the JGU and MIT protocols, respectively. Differences were most pronounced in the lower tertile, where OPT yielded values 43% and 55% higher than the JGU and MIT protocols, respectively. This pattern is consistent with more efficient release of hypermodified ribonucleosides, such as taurine modifications, by NP1 under optimal conditions. In the upper tertile, the divergence from the MIT protocol was driven largely by m^1^A, which was 2.6-fold higher with the OPT protocol.

Comparison of the representative modifications from each group confirmed these trends. For Group 1 modifications, the OPT protocol yielded the lowest levels of m^6^A and m^3^U among all four protocols, indicating minimal Dimroth rearrangement and deamination, and preserved m^1^A, m^3^C, and m^7^G at levels close to those obtained with the Brown protocol and well above those obtained with the MIT protocol (Fig. 4b). Notably, thiolated uridines showed evidence of a related artifact: oxidative desulfuration under alkaline conditions.^29^ Levels of s^2^U in mitochondrial small RNA and mcm^5^s^2^U in cellular small RNA were markedly lower with the JGU protocol, whereas levels of its desulfuration product mcm^5^U were higher in the cellular small RNA (Fig. 4c). The JGU protocol is the only one performed at alkaline pH without antioxidants, conditions that favor oxidative desulfuration of 2-thiouridines to the corresponding uridine derivatives as the predominant products.^29^ By contrast, the MIT protocol, which also operates at pH 8.0 but includes BHT and DFOA, preserved these modifications, and the mcm^5^s^2^U standard likewise remained >92% intact after 6-h incubation in MIT buffer with or without enzymes (Fig. 4c). Together, these results suggest that thiolated uridines underwent partial desulfuration during hydrolysis with the JGU protocol, potentially also contributing to its low τm^5^s^2^U levels in mitochondrial small RNA (Figs. 2c and 4d). Although oxidative desulfuration also occurs under acidic conditions, it proceeds at a much slower rate and predominantly yields 4-pyrimidinone derivatives.^29^ The OPT protocol preserved these modifications under mildly acidic conditions, consistent with the protective effect of the antioxidant BHT. Formation of these products could not be assessed directly because the corresponding standards were unavailable.

The OPT protocol also addressed most nuclease- and matrix-dependent differences. For Group 2 modifications, the OPT protocol recovered mchm^5^U, OHyW, and τm^5^U at levels comparable to or higher than those obtained with the Brown protocol and far exceeding those obtained with the JGU and MIT protocols (Fig. 4d). Levels of Q and τm^5^s^2^U were 32% and 19% lower, respectively, with the OPT protocol than with the Brown protocol, but remained substantially higher than with the JGU and MIT protocols. Although manQ and galQ could not be corrected for matrix effects, their uncorrected levels followed a similar pattern (Fig. 4e). For Group 3 modifications, matrix-corrected levels of m^5^C, D, Ψ, and ncm^5^U were comparable between the OPT and Brown protocols, whereas D and Ψ remained 1.3–1.7-fold higher with the JGU and MIT protocols (Fig. 4f). These residual differences may reflect enzyme-derived matrix effects not captured by the enzyme-free correction, differences in release, or both; distinguishing these contributions would require the corresponding isotope-labeled internal standards. Together, these comparisons indicate that the discrepancies among the established protocols observed in Fig. 1 largely reflect alkaline conversion, nuclease choice, and matrix effects, each of which is addressed by the OPT protocol. The OPT protocol thus matches the performance of the best-established protocol for most modifications while minimizing conversion artifacts in a single-step reaction free of MS-incompatible components.

### Other protocol-dependent differences

For the remaining modifications that differed among the established protocols, matrix-corrected levels obtained with the OPT protocol generally agreed with those of the protocols least affected by the corresponding artifacts (Extended Data Fig. 4). m^5^Cm and m^5^Um in cellular small RNA showed opposing trends, with m^5^Cm highest with the Brown protocol and m^5^Um highest with the MIT protocol. This pattern could reflect deamination of m^5^Cm to m^5^Um, although m^5^Cm was stable under all incubation conditions tested (Extended Data Fig. 3), and such a conversion has not been reported. A contribution from contaminating cytidine deaminases nevertheless cannot be excluded. Alternatively, the trends may reflect nuclease specificity, as m^5^Um release was lower in the presence of NP1, whereas m^5^Cm release was lowest with Benz and PDE I (Fig. 3c). However, neither explanation fully accounts for the observed differences, and their basis remains to be established.

Inosine (I) levels were comparable among protocols in cellular small RNA but differed in cellular large RNA, with the highest levels obtained using the Brown protocol, intermediate and similar levels using the MIT and OPT protocols, and the lowest levels using the JGU protocol (Extended Data Fig. 4). This pattern is consistent with residual adenosine deamination during hydrolysis: in small RNA, any such contribution may be masked by the high endogenous I content of tRNA, whereas large RNA contains little endogenous I (155-fold lower than that of small RNA with the JGU protocol) but abundant adenosine, so even minor deamination could contribute substantially to the measured I signal. The highest levels with the Brown protocol are consistent with the I formation observed with FastAP in our previous study,^18^ and the similar levels between the MIT and OPT protocols, which share the same phosphatase and coformycin concentration, suggest that this coformycin concentration, ∼50-fold lower than that of pentostatin (4-fold more potent than coformycin) in the JGU protocol,^30^ did not fully suppress deaminase activity. Measurement of I in cellular large RNA should therefore be interpreted with caution. Although this contribution is likely negligible for tRNA or other I-rich RNAs, analysis of RNA with low endogenous I content, such as rRNA and mRNA, may require optimization of the deaminase inhibitor concentration.

Of the remaining modifications, i^6^A and ac^4^C levels in cellular small RNA were lower with the Brown protocol but comparable among the other three protocols, indicating that acidic hydrolysis conditions alone do not explain these differences and their cause remain unresolved. Differences in ms^2^i^6^A and the low-abundance mcm^5^Um were less certain, owing to large buffer-dependent matrix effects and low signal intensity, respectively. Overall, the OPT protocol resolved the protocol-dependent discrepancies for most of these modifications, although several residual differences remain unexplained.

### Phosphodiesterase II does not broadly improve ribonucleoside release

We also tested whether supplementing the OPT protocol with phosphodiesterase II (PDE II), a 5′→3′ exonuclease that is active under mildly acidic conditions,^31^ further improved ribonucleoside release from cellular small RNA. For 38 of 43 modifications, levels changed by less than 20%, the CV reported for relative quantification in our previous inter-laboratory study (Extended Data Fig. 5a). Among the remaining modifications, ncm^5^U and acp^3^U increased by 2.0- and 1.7-fold, respectively, m^5^Um decreased by 36%, and m^7^G and m^3^U increased marginally, by 23% and 21%, respectively. Because efficient acp^3^U release required PDE I (Fig. 3c),^19^ the additional increase with PDE II may reflect cleavage of short acp^3^U-containing oligonucleotides that are inefficiently hydrolyzed by PDE I. The basis for the increase in ncm^5^U remains unclear. Because both ncm^5^U and acp^3^U elute early and are sensitive to matrix effects (Fig. 2f), contributions from PDE II and its storage buffer to the observed increases cannot be excluded. Nevertheless, we did not include PDE II in the OPT protocol because of its limited benefit, its tenfold higher cost per unit than PDE I, and its reported contamination with deaminases.^31^ The RNA-free enzyme control containing PDE II also showed a high I signal (Extended Data Fig. 5b), underscoring the importance of RNA-free hydrolysis controls for identifying enzyme-derived background.

## Discussion

RNA hydrolysis is a foundational step in LC-MS/MS-based ribonucleoside analysis, which is widely used to profile the human epitranscriptome, study modification enzymes and their roles in disease, and assess the quality of RNA therapeutics.^15,18,21^ Our literature survey identified 21 representative protocols spanning four families, with substantial differences in reaction pH, enzyme combinations, additives, and incubation time (Supplementary Table 1). Given the chemical diversity of RNA modifications, these protocols cannot be assumed to release and preserve all modifications equally. Nevertheless, they are typically adopted without modification-specific validation, and their performance had not previously been compared systematically. By comparing three established protocols representing the two most common families, we found that two-thirds of the 48 human RNA modifications examined showed protocol-dependent differences and traced these differences to alkaline conversion, nuclease choice, and matrix effects. Because these mechanisms arise from reaction features shared by other protocols, we expect our findings to extend beyond the three examined here. The choice of hydrolysis protocol is therefore not merely a technical detail but a major determinant of the measured modification profile, and it must be considered when interpreting and comparing RNA modification data.

Each mechanism has a distinct consequence for biological interpretation: nuclease choice can cause modifications to be missed, alkaline and oxidative conditions can create or destroy modifications, and matrix effects can mask genuine differences or produce apparent ones. The most pronounced effects involved the taurine-containing modifications of mitochondrial tRNA, whose loss is implicated in mitochondrial diseases such as MELAS and MERRF.^22^ In our experiments, τm^5^U was undetectable without NP1, whereas τm^5^s^2^U was nearly undetectable both without NP1 and with NP1 at alkaline pH. To our knowledge, this requirement for NP1 has not previously been reported. Together with the established requirement for PDE I to release 2′-O-methylated ribonucleosides,^20^ this finding highlights the importance of modification-specific nuclease selection. A third taurine-containing modification, τm^5^h^2^U, was recently identified as a product of oxidative desulfuration of τm^5^s^2^U.^32^ Our findings therefore indicate that Benz-based protocols can yield false negatives for τm^5^U and τm^5^s^2^U and raise the possibility that τm^5^h^2^U is similarly affected. Conversely, hydrolysis without antioxidants could artificially convert τm^5^s^2^U into τm^5^U or τm^5^h^2^U, leading to underestimation of the precursor and overestimation of its conversion products. These errors would be particularly consequential when analyzing precious clinical samples, in which mitochondrial enrichment may not be feasible due to sample availability and taurine-containing modifications must instead be measured in small RNA or even in total RNA.

Several modifications were artificially created or destroyed during hydrolysis. Under alkaline conditions, m^1^A, m^3^C, and m^7^G were partially converted to m^6^A, m^3^U, and a ring-opened form of m^7^G, respectively, leading to underestimation of the parent modifications and overestimation of m^6^A and m^3^U. The resulting artifactual m^6^A and m^3^U could be misinterpreted as genuine methylation, particularly in tRNA-rich samples in which their precursors are abundant. Similarly, because desulfuration of 2-thiouridines also occurs naturally in cells,^32,33^ hydrolysis-induced oxidative desulfuration could mimic a physiological signal, antioxidants should therefore be included whenever thiolated uridines are analyzed. Residual adenosine deamination, although negligible relative to endogenous I in tRNA, could confound studies of A-to-I editing in mRNA, highlighting the need to optimize deaminase inhibitor concentrations for this application. Finally, commercial enzyme preparations can introduce contaminants, as illustrated by PDE II, underscoring the value of RNA-free hydrolysis controls.

Matrix effects proved equally consequential, because they both created and concealed differences between protocols. Salt adducts and ion suppression by components of the hydrolysis reaction are recognized sources of analytical bias. Here, assessment of 58 ribonucleoside standards in four reaction buffers showed that matrix effects were strongest for early-eluting ribonucleosides. For example, the use of non-volatile salt and detergent in the FastAP buffer suppressed D, Ψ, m^5^C, and ncm^5^U signals up to 75%, and the pentostatin used in the JGU buffer co-eluted and strongly suppressed m^1^A, producing an apparent difference between the JGU and MIT protocols. Pentostatin has been reported to co-elute with guanosine under other chromatographic conditions,^19^ illustrating that the modifications and the extent affected by ion suppression depend on the analytical setup and chromatographic separation. The concentrations of adenosine deaminase inhibitors, such as pentostatin and coformycin, should therefore be optimized to balance effective inhibition of residual deamination against potential matrix effects. Conversely, suppression of τm^5^U by 80% in the Brown buffer concealed a 4.1-fold advantage relative to the JGU protocol. Such suppression may push low-abundance modifications below LOD on less sensitive instruments, causing them to be reported as absent.

Beyond these immediate effects, non-volatile and other MS-incompatible components can accumulate in the LC system and ion source, compromising long-term sensitivity and robustness.^34^ Because non-volatile components cannot be removed by vacuum drying, their introduction into hydrolysis buffers should be avoided wherever possible. In our experience, vacuum drying RNA samples before hydrolysis improved chromatographic peak shapes of early-eluting ribonucleosides, possibly by removing residual volatile solvents, such as ethanol or isopropanol, carried over from biological samples and RNA purification. Although commonly used, calibration curves prepared in water and without the use of isotope-labeled internal standard do not correct for matrix effects, which can compromise the accuracy of absolute quantification. We therefore recommend minimizing MS-incompatible components in hydrolysis buffers and assessing matrix effects in the complete reaction matrix on the analytical platform used for measurement.

The OPT protocol was designed to minimize these artifacts. Its central premise arose from the observation that the Brown protocol, although nominally adjusted to pH 8.0 for dephosphorylation, remained mildly acidic while supporting efficient dephosphorylation, indicating that a separate alkaline step is unnecessary. The OPT protocol combines a single mildly acidic hydrolysis step with the omission of MS-incompatible additives, thereby addressing all three sources of bias: alkaline conversion, nuclease-dependent release, and matrix effects. These conditions preserved most modifications, although measured levels of Q and its derivatives were lower than with the Brown protocol, and those of D and Ψ were lower than with the JGU and MIT protocols. These differences may reflect a requirement for neutral or alkaline pH for full PDE I and CIAP activity. Volatile alkaline buffers, such as ammonium bicarbonate, offer an MS-compatible means of increasing reaction pH, but have been shown to convert carbonothiolated nucleosides into amino and imino artifacts.^35^ Thus, no single set of conditions was optimal for every modification. Nevertheless, the OPT protocol matched the best-performing protocols for most modifications and uses enzymes and components common to established protocols, which should facilitate its adoption by any laboratories.

Our results also caution against using canonical ribonucleoside recovery as the sole measure of hydrolysis completeness. Although canonical ribonucleoside recovery remained unchanged between 1 and 6 h of incubation, residual RNA fragments were still detectable at 1 h. Such slowly digested fragments may be enriched in modified or structured regions, so terminating hydrolysis when canonical recovery appears complete could lead to underestimation of modified ribonucleosides. Conversely, recovery below 100% for cellular RNA does not necessarily indicate incomplete hydrolysis, because the input amount is estimated from absorbance. We therefore recommend assessing residual RNA fragments at least once when establishing or modifying a hydrolysis protocol. This assessment can be performed using a Bioanalyzer, TapeStation, or Fragment Analyzer after removing enzymes from the hydrolysate.

This study has several limitations. First, we used relative quantification because all four protocols were applied to identical RNA preparations and our aim was to compare protocols rather than determine modification stoichiometry, which is also influenced by RNA isolation and fractionation. Isotope-labeled standards were unavailable for many modifications, and their selective use would have introduced different levels of correction within the comparison. Nevertheless, absolute quantification would not eliminate the biases identified here. Isotope-labeled ribonucleoside standards can correct for matrix effects and, when added before hydrolysis, partly account for degradation of released ribonucleosides. They do not, however, correct for incomplete release or artifactual formation of products such as m^6^A; these processes require controls at the RNA level, such as metabolically labeled RNA. A full set of isotope-labeled standards would also increase the number of concurrent MRM transitions. At a fixed cycle time, a doubling of concurrent transitions would approximately halve the available dwell time per transition, potentially compromising sensitivity and precision,^36^ particularly in the crowded early-eluting region in our setup. Second, our matrix-effect corrections were based on enzyme-free buffers and therefore did not account for components introduced with the enzyme preparations, including their storage buffers. Several protocol-dependent differences remain unexplained, and the corresponding isotope-labeled standards could help determine whether residual matrix effects contribute to these differences. Third, we analyzed 48 of the 70+ modifications reported in human RNA.^4^ Because the identified mechanisms act on shared chemical features, they may also affect untested N-methylated (m^4^C and m^2,7^G), 2′-O-methylated (m^4^Cm), and hypermodified (yW derivatives) ribonucleosides. Their applicability to these modifications remains to be established, however, and modifications with distinct chemistry, such as m^1^acp^3^Ψ, f^6^A, and h^2^U and its derivatives mcm^5^h^2^U and τm^5^h^2^U, require further testing. Finally, all comparisons were performed in one laboratory on one analytical platform using human RNA, which was intended to isolate protocol-dependent effects from inter-laboratory variation. Because hydrolysis acts on purified RNA, the underlying chemical mechanisms are expected to apply across cellular sources, although their impact may vary with RNA composition. Matrix effects may also differ between LC-MS/MS configurations, and we therefore recommend that users assess matrix effects and optimize chromatographic separation on their own platforms.

Beyond human RNA, the same principles are likely to matter for organisms with different modification repertoires. Cyclic t^6^A, found in bacteria and yeast,^6,37^ is readily hydrolyzed to t^6^A, reacts with primary amines such as Tris and with glycerol from enzyme storage buffers under mildly alkaline conditions,^38–40^ and forming adducts that have been mistaken for novel modifications. The Tris-free, mildly acidic conditions of the OPT protocol may help minimize these reactions, although this remains to be tested. Control of reaction pH, nuclease choice, and matrix effects is likewise important for the quality control of modified mRNA and oligonucleotide therapeutics, where accurate quantification of modified nucleosides is required. For large-scale efforts such as the International Human RNome Project, harmonized, mechanistically informed, and validated hydrolysis workflows, together with shared reference materials and a comprehensive set of isotope-labeled internal standards, will be important for comparable modification measurements across laboratories.

## Online Methods

### Cell culture, mitochondria enrichment, and cell lysis

HEK293T cells (ATCC, CRL-3216) were cultured in T175 flasks containing Dulbecco’s modified Eagle’s medium (Gibco, 11995073) supplemented with 10% fetal bovine serum (R&D Systems, S11150) and 1% penicillin-streptomycin (Gibco, 15140122) and maintained at 37 °C in a humidified incubator with 5% CO₂. For total cellular RNA isolation, culture medium was aspirated from cells at ∼80% confluence, and cells were lysed directly in TRI reagent (Sigma, T9424). Lysates were collected using cell scrapers, homogenized by pipetting, aliquoted into 1-mL fractions, and stored at – 80 °C before further processing.

For mitochondria enrichment, all steps were performed on ice or at 4 °C unless stated otherwise. Cells were rinsed with prewarmed 1x phosphate-buffered saline (PBS), detached by trypsinization (Gibco, 25200072), and pelleted by centrifugation at 300 × g for 5 min. Mitochondria were enriched using the Qproteome Mitochondria Isolation Kit (Qiagen, 37612) according to the manufacturer’s instructions, with minor modifications. Briefly, a cell pellet containing < 1 × 10^7^ cells was first washed with 1 mL ice-cold 1x PBS (Gibco, 10010023) and centrifuged at 300 × g for 5 min. The cell pellet was resuspended in 0.75 mL ice-cold Lysis Buffer and incubated for 10 min on a tube rotator. The lysate was centrifuged at 1,000 × g for 10 min, after which the supernatant was carefully removed. The pellet was resuspended in 1 mL ice-cold Disruption Buffer and disrupted by passing the suspension 10 times through a 26-gauge needle attached to a 1-mL syringe. The lysate was then centrifuged at 1,000 × g for 10 min. The supernatant was transferred to a new 1.5-mL RNase-free microcentrifuge tube and centrifuged again at 15,000 × g for 10 min to pellet the mitochondria. The mitochondrial pellet was washed by resuspension in 1 mL ice-cold Mitochondria Storage Buffer and pelleted by centrifugation at 15,000 × g for 20 min. The resulting pellet was lysed in 1 mL TRI reagent and stored at – 80 °C before further processing.

### RNA isolation

For the isolation of total cellular and mitochondrial RNA, the corresponding lysates were thawed on ice, incubated at room temperature for 5 min, and supplemented with 0.2 mL chloroform. The TRI Reagent–chloroform mixture was shaken vigorously for 15 s, incubated at room temperature for 3 min, and centrifuged at 12,000 × g for 15 min at 4 °C. The upper aqueous phase was transferred to a new 1.5-mL RNase-free microcentrifuge tube, adjusted to 70% ethanol by addition of pure ethanol, and processed using the PureLink miRNA Isolation Kit (Invitrogen, K157001) according to the manufacturer’s instructions. Both total cellular and mitochondrial RNA were further fractionated into large RNA (>200 nt) and small RNA (<200 nt; ≥85% tRNA) fractions using the two-column method described in the PureLink miRNA Isolation Kit protocol. Four RNA preparations were obtained and used in this study: total cellular RNA, cellular large RNA, cellular small RNA, and mitochondrial small RNA. RNA concentration was measured using a NanoPhotometer N60 (Implen). RNA integrity was assessed using an Agilent 2100 Bioanalyzer with RNA 6000 Pico and Small RNA kits (Extended Data Fig. 1a).

### RNA hydrolysis

RNA hydrolysis was performed using three previously established protocols, Brown (formerly UC), JGU, and MIT, and an optimized protocol (OPT) developed in this study. These protocols differ in the maximum RNA input, buffer composition, reaction pH, enzyme combinations and concentrations, and incubation times. To facilitate comparison across protocols, the reaction volumes were standardized and a common internal standard, [^15^N_5_]-2’-deoxyadenosine (^15^N_5_-dA; NLM-389), was included in each protocol to monitor instrument performance over time. The concentrations of all other reaction components were maintained as specified in the original protocols. Additional protocol-specific modifications are indicated below, where applicable. For each protocol, enzyme control reactions were prepared identically but without the addition of RNA. Unless otherwise indicated, hydrolysates were centrifuged at 3,000 × g for 10 min at 4 °C and analyzed immediately by LC-MS/MS.

In the <u>Brown protocol</u>, RNA (≤ 4 µg) was first hydrolyzed in a 23-µL reaction containing 24.8 mM ammonium acetate (NH_4_OAc; pH 5.0), 22 µM zinc chloride (ZnCl_2_), 0.3 U nuclease P1 (NP1; US Biological, N7000), 0.1 U snake venom phosphodiesterase I (PDE I; Sigma, P3243), 2.3 ng coformycin (adenosine deaminase inhibitor; NCI, 27781713), 50 nM ^15^N_5_-dA, and RNase-free water (Invitrogen, AM9938). Unlike the original UC protocol, which did not include an adenosine deaminase inhibitor, the Brown protocol was supplemented with coformycin to prevent artifactual A-to-I deamination, as demonstrated in our previous study. Following incubation at 37 °C for 2 h, 2.4 µL of 10x FastAP reaction buffer (pH 8.0; Thermo Scientific, EF0651) and 1 µL FastAP thermosensitive alkaline phosphatase (1 U/µL) were added, and the reaction was incubated for another 1 h at 37 °C for dephosphorylation. To avoid potential loss or alteration of RNA modifications during vacuum drying and reconstitution, the Brown protocol was modified by bringing the hydrolysate to a final volume of 40 µL with RNase-free water after hydrolysis. To determine the effective pH of the dephosphorylation step, a mock reaction without RNA and enzymes was scaled up proportionally to 5 mL, and the pH was measured with a calibrated pH meter after addition of FastAP buffer. In the <u>JGU protocol</u>, RNA (≤ 10 µg) was hydrolyzed in a 40-µL reaction containing 5 mM Tris (pH 8.0), 1 mM magnesium chloride (MgCl_2_), 10 U benzonase (Benz; Sigma, E8263), 0.6 U NP1, 0.2 U PDE I, 0.2 U calf intestinal alkaline phosphatase (CIAP; Sigma, P6774), 200 ng pentostatin (adenosine deaminase inhibitor; Sigma, 116860), 50 nM ^15^N_5_-dA, and RNase-free water. The reaction was incubated at 37°C for 2 h. In the <u>MIT protocol</u>, RNA (≤ 5 µg) was hydrolyzed in a 40-µL reaction containing 5 mM Tris (pH 8.0), 2.5 mM MgCl_2_, 6.4 U Benz, 0.12 U PDE I, 4 U CIAP, 4 ng coformycin, 0.1 mM deferoxamine (antioxidant; Sigma, D9533), 0.1 mM butylated hydroxytoluene (BHT; antioxidant; Sigma, W218405), 50 nM ^15^N_5_-dA, and RNase-free water. The reaction was incubated at 37°C for 6 h. In the <u>OPT protocol</u>, RNA (≤ 10 µg) was hydrolyzed in a 40-µL reaction containing 25 mM NH_4_OAc (pH 5.4), 25 µM ZnCl_2_, 2.5 mM MgCl_2_, 0.1 mM BHT, 0.52 U NP1, 0.16 U PDE I, 4 U CIAP, 4 ng coformycin, 50 nM ^15^N_5_-dA, and RNase-free water. The reaction was incubated at 37°C for 2 h. To test whether release of modified ribonucleosides could be further improved, we supplemented the OPT protocol with 0.16 U phosphodiesterase II (PDE II; Sigma, P9041), a 5′→3′ exonuclease that is active at mildly acidic conditions and performed three independent hydrolysis reactions.

### LC-MS/MS analysis

LC-MS/MS was performed on an Agilent 1290 Infinity II UHPLC system equipped with an in-line diode array detector (DAD) and coupled to an Agilent 6495C triple quadrupole mass spectrometer. Depending on the experiment, 1 – 1000 ng of hydrolyzed RNA was injected onto a Waters ACQUITY UPLC BEH C18 column (50 × 2.1 mm i.d., 1.7 µm; Waters, 186002350) protected with an ACQUITY in-line filter (0.2 µm; Waters, 205000343). The column was maintained at 30 °C and operated at a flow rate of 0.3 mL/min. The mobile phases consisted of buffer A (0.02% formic acid in water) and buffer B (0.02% formic acid in 70% aqueous acetonitrile). The gradient of buffer B was programmed as follows: 0–5 min, 0–1%; 5–7 min, 1– 3%; 7–9 min, 3–7%; 9–10 min, 7–10%; 10–12 min, 10–12%; 12–13 min, 12–15%; 13–15 min, 15–20%; 15–16 min, 20–75%; 16–17 min, 75–100%; 17–20 min, 100%; 20–21 min, 100–0%; and 21–27 min, 0%.

The DAD was set to 260 nm for detection of canonical ribonucleosides. The JetStream electrospray ionization source was operated in positive-ion mode using the following optimized parameters: drying gas temperature, 200 °C; gas flow, 11 L/min; nebulizer, 20 psi; sheath gas temperature, 300 °C; sheath gas flow, 12 L/min; capillary voltage, 3000 V; and nozzle voltage, 0 V. MS/MS data were acquired using dynamic multiple reaction monitoring, with retention time windows of ± 2 min and collision energies optimized for maximal sensitivity.

### Peak identification and relative quantification

LC-MS/MS data were processed using Agilent Qualitative Analysis Navigator and QQQ Quantitative Analysis software (version 10.2). Modified ribonucleosides were identified by matching retention times and precursor-to-product ion transitions to those of synthetic standards (Supplementary Table 6). galQ, manQ, and ncm^5^Um, for which synthetic standards were unavailable, were identified on the basis of their precursor-to-product ion transitions and retention times reported previously. The limit of detection (LOD) and lower limit of quantification (LOQ) were defined as the analyte peak heights corresponding to signal-to-noise ratios of 3 and 10, respectively. Raw peak areas for each modified ribonucleoside were normalized to the summed peak areas of the four canonical ribonucleosides detected by the DAD to obtain normalized peak areas (NPA). Unless stated otherwise, protocols were initially compared using uncorrected NPA values, which reflect the results a user of each protocol would obtain. Absolute quantification based on calibration curves prepared in water, as used in our previous inter-laboratory study, does not correct for buffer-dependent matrix effects and is therefore subject to the same bias. Matrix effects were instead quantified separately, and matrix-corrected NPA values were calculated where indicated as NPA/(1 + ME/100), where ME is the matrix effect (%) for the corresponding modification and buffer. Unless otherwise stated, data are presented as mean ± s.d. of three independent reactions.

### Agreement between protocols

Cellular large RNA, cellular small RNA, and mitochondrial small RNA were hydrolyzed in three independent reactions per protocol and analyzed as described above. Each modification was represented by one data point per pairwise comparison, consisting of its mean NPA from three independent hydrolysis reactions under each of the two protocols, measured in the RNA preparation matching its reported RNA class of origin. For modifications detected and reported in more than one RNA class, the class most frequently reported in the literature or with the highest NPA values was used. Because NPA values spanned more than five orders of magnitude (∼2 to 6 × 10⁵), modifications were ranked by their mean NPA across protocols and divided into lower, middle, and upper tertiles (n = 16 each), both for visualization and to prevent modifications with high NPA from dominating the agreement statistics; agreement was evaluated both overall and within each tertile. Lin’s concordance correlation coefficient was used to quantify how closely the NPA values obtained with two protocols fell on the line of identity (x = y), with a value of 1 indicating perfect agreement, and was calculated using the StatsToDo online calculator (https://www.statstodo.com/LinCCC.php). Deming regression was used to identify proportional differences between protocols, and a slope whose 95% confidence interval (CI) excluded 1 indicated that one protocol yielded systematically higher or lower NPA values than the other. Bland–Altman analysis was used to assess systematic differences between protocols and the range within which individual modification levels differed. For each modification, the percent difference in NPA was calculated as (A − B)/[(A + B)/2] × 100, where A and B denote the first and second protocol in each comparison. A bias whose 95% CI excluded 0 indicated a systematic difference between protocols, and the 95% limits of agreement (LoA) estimated the range of differences between two protocols expected for individual modifications. Deming regression and Bland–Altman analyses were performed on mean NPA values in GraphPad Prism (version 11.0).

### Differential analysis between protocols

To identify modifications that differed significantly between protocols, all modifications quantified above the LOQ with at least one protocol in each of the three RNA preparations were included. For each protocol pair (Brown–JGU, Brown–MIT, and JGU–MIT), log₂-transformed NPA values from three independent hydrolysis reactions were compared by multiple unpaired t-tests with Welch’s correction in GraphPad Prism. The log₂ protocol ratio was calculated as the difference between the mean log₂ NPA values of the first and second protocol in each comparison. Within each protocol pair, p values from all tests (one test per modification in each RNA preparation) were corrected for multiple comparisons using the two-stage step-up procedure of Benjamini, Krieger, and Yekutieli to obtain q values. Differences with |log₂ protocol ratio| ≥ 0.5 (1.41-fold in either direction) and q < 0.01 were considered significant, and a modification was considered significantly different in a given comparison if these criteria were met in at least one RNA preparation. The fold-change threshold was chosen to exceed the ∼20% coefficient of variation reported for relative quantification in our previous inter-laboratory study and to match the largest difference observed between the two most concordant protocols in the agreement analysis (95% LoA of −25 to 34% for JGU–MIT in the upper tertile excluding m^1^A, corresponding to log₂ ratios of −0.36 to 0.50). Values below the LOD were assigned a log₂ NPA of 0; this applied only to τm^5^U in all MIT hydrolysates, for which the resulting log₂ ratios indicate non-detection rather than measured fold changes. No values fell between the LOD and LOQ. Modifications were classified as differing among all three protocols (significant in all three comparisons), deviating in a single protocol (significant in both comparisons involving that protocol but not in the third), or differing in one comparison only.

### Stability of RNA modifications during hydrolysis

The stability of m^1^A, m^3^C, m^5^C, m^5^Cm, m^7^G, m^2,2,7^G, mcm^5^s^2^U, yW, and OHyW was evaluated by incubating the corresponding synthetic standards (100 nM each) in the MIT reaction buffer (pH 8.0) and the OPT reaction buffer (pH 5.4). Chemical stability was assessed in the absence of enzymes, and the potential contributions of enzymatic activity and enzyme contaminants were assessed by including the enzymes specified in the respective protocol. Samples under each of the four conditions (MIT or OPT buffer, with or without enzymes) were incubated at 37 °C for 1, 2, 3, 4, or 6 h, and each sample was analyzed by LC-MS/MS in three replicate injections. The relative abundance of each modification was calculated as its raw peak area at each time point divided by that of a control sample kept on ice until analysis (0 h) and multiplied by 100%. Formation of m^6^A from m^1^A and of m^3^U from m^3^C was quantified using calibration curves of m^6^A and m^3^U prepared in the respective reaction buffer and expressed as yield %, calculated as the molar amount of product formed divided by the initial molar amount of the precursor and multiplied by 100.

### Contribution of individual enzymes to ribonucleoside release

The contribution of each enzyme to RNA hydrolysis was investigated using cellular small and large RNA in an OPT-based reaction system. CIAP (4 U) was included in all 40-µL reactions for dephosphorylation, whereas Benz (6.4 U), NP1 (0.52 U), and PDE I (0.16 U) were tested individually, in all pairwise combinations, and in combination; the concentrations of all other reaction components were kept constant. Equal amounts of RNA (400 ng) were hydrolyzed under each condition in three independent reactions, and the hydrolysates were centrifuged and analyzed by LC-MS/MS. Release of canonical ribonucleosides was quantified from their summed raw UV peak areas, and release of modified ribonucleosides from their NPA values. For the canonical ribonucleosides and each modification, values were expressed as a percentage of the highest value obtained among all enzyme combinations (relative abundance %). The relative abundance of modified ribonucleosides across enzyme combinations was visualized as a heatmap generated in Morpheus (https://software.broadinstitute.org/morpheus/). For comparison of NP1 and Benz for representative modifications, NPA values were expressed relative to NP1 combined with PDE I. Because τm^5^U and τm^5^s^2^U are confined to mitochondrial tRNA, these modifications were instead compared in mitochondrial small RNA hydrolyzed with the OPT protocol (NP1-based) and the MIT protocol (Benz-based), and their NPA values were expressed relative to the OPT protocol.

### Matrix effects of hydrolysis buffers

Matrix effects (ME) associated with each hydrolysis protocol were evaluated by preparing RNA-free calibration standards in RNase-free water and in the enzyme-free reaction buffers of the Brown, JGU, MIT, and OPT protocols. All sample preparation steps were performed on ice to preserve modification stability. Synthetic standards of 54 modified ribonucleosides were prepared at 100 µM, combined into two standard mixtures (A and B) at 2.5 µM, and serially diluted in each diluent to generate calibration series of up to 10 concentrations spanning 0.125–2,500 fmol. Modifications known to undergo chemical conversion into other modifications were assigned to a different mixture from their conversion products (for example, m^1^A and m^3^C in mixture A, and m^6^A and m^3^U in mixture B), so that any product formed during sample preparation would not be confounded with the corresponding standard. The composition of each mixture is listed in Supplementary Table 6. Standards of the four canonical ribonucleosides were prepared at 8 µM, combined into a single mixture, and serially diluted to generate calibration series of up to 5 concentrations spanning 5–2,000 fmol. For each ribonucleoside, calibration curves were constructed using only the concentrations detected above the LOQ in all diluents, with a minimum of 5 concentrations per curve, so that slopes were compared over the same concentration range in every buffer. All calibration curves were analyzed by LC-MS/MS and fitted by linear regression. The ME for each ribonucleoside in each buffer was calculated as ME (%) = [(slope in buffer / slope in water) – 1] × 100, with negative and positive values indicating ion suppression and enhancement, respectively. Because MEs were determined in enzyme- and RNA-free buffers, they do not account for contributions from the enzymes or the RNA hydrolysate itself. MEs across the hydrolysis buffers were visualized as a heatmap generated in Morpheus, with ribonucleosides ordered by retention time.

### Hydrolysis efficiency determination

An unmodified 80-nt RNA oligonucleotide (80-mer; 5′-ACCCACGGCAGAGUGUGUGUGGCCCACGCGAUUCGUGAAUAACAUAACUAUGAGUAGGAUAAGGAAUGUCACCUAACAGC-3′; Integrated DNA Technologies) was hydrolyzed using the OPT protocol at inputs of 15–95 pmol, and purified total cellular RNA (1 µg) was hydrolyzed using the Brown, JGU, MIT, and OPT protocols, in three independent reactions each. Hydrolysates were analyzed by LC-MS/MS, and the four canonical ribonucleosides were quantified from their UV absorbance using external calibration curves of synthetic standards (5–1000 pmol). For the 80-mer, the measured molar amounts of the four ribonucleosides were converted to the corresponding molar amounts of nucleotides, and hydrolysis efficiency (%) was calculated as their sum divided by the theoretical molar amount of nucleotides in the input oligonucleotide, calculated from its sequence, multiplied by 100. For total cellular RNA, the molar amounts of the four ribonucleosides were converted to nucleotide mass using the molecular weights of the corresponding nucleoside monophosphates and summed. Hydrolysis efficiency (%) was calculated as this total canonical nucleotide mass divided by the nominal amount of RNA injected, determined by NanoPhotometer measurement of the RNA used for hydrolysis, multiplied by 100. To optimize the incubation time, 1 µg of total RNA was hydrolyzed with the OPT protocol for 1, 2, 3, 4, or 6 h. To assess the linearity of hydrolysis across RNA inputs, 1, 2.5, 5, and 10 µg of total RNA were hydrolyzed.

To monitor the progress of hydrolysis, 10 µg of total RNA was hydrolyzed with the OPT protocol in a 40-µL reaction, and residual RNA fragments were analyzed after 5, 15, and 30 min, 1 h, and 2 h. At each time point, 35 µL of hydrolysate was mixed with 35 µL phenol–chloroform–isoamyl alcohol (25:24:1; pH 5.2; Thermo Scientific Chemicals, J62336), vortexed, and centrifuged at 12,000 × g for 3 min. The upper aqueous phase (30 µL) was transferred to a new 1.5-mL RNase-free microcentrifuge tube and mixed with 60 µL Oligo Binding Buffer and 480 µL ethanol. RNA fragments were purified using the Oligo Clean & Concentrator kit (Zymo Research; D4061) according to the manufacturer’s instructions and eluted in 30 µL RNase-free water. RNA concentration was measured using the NanoPhotometer, and eluates were diluted to 1 ng/µL, with 1 ng loaded per sample. Fragment size distributions were analyzed using the Agilent RNA 6000 Pico (5067-1513) and Small RNA assays (5067-1548).

### Use of large language models

Claude Opus 5.5 (Anthropic; November 2026) was used to edit the manuscript text to improve readability and clarity. The authors designed the study, performed all experiments and data analyses, and reviewed, revised and verified all content, and take full responsibility for the manuscript.

## Data Availability

All data needed to interpret the findings are provided in the article and its Supplementary Information. Raw LC-MS/MS data have been deposited to the ProteomeXchange Consortium (http://proteomecentral.proteomexchange.org) via the PRIDE (http://www.ebi.ac.uk/pride/) partner repository under dataset identifier PXD088835. Source data are provided with this paper.

## Acknowledgements

We thank Vivian G. Cheung (Brown University), Patrick A. Limbach (Brown University), and Mark Helm (Johannes Gutenberg University) for helpful discussions of the results. All authors are members of the Human RNome Project Consortium (https://humanrnomeproject.org).

## Funding

This work was supported by a grant from the Warren Alpert Foundation. C.-K.C. was supported by the Human Frontier Science Program Fellowship LT0013/2025-C (DOI: 10.52044/HFSP.LT00132025-C.pc.gr.230370)

## Author contributions

C.-K.C. designed and performed the experiments, analyzed and interpreted the data. P.C.D. oversaw the study design and analysis. C.-K.C. and P.C.D. drafted the original manuscript. J.S. and M.S.D. contributed critical insights into data interpretation. A.R. assisted RNA isolation. All authors reviewed the manuscript and approved the final version.

---

**Extended Data Fig. 1.**
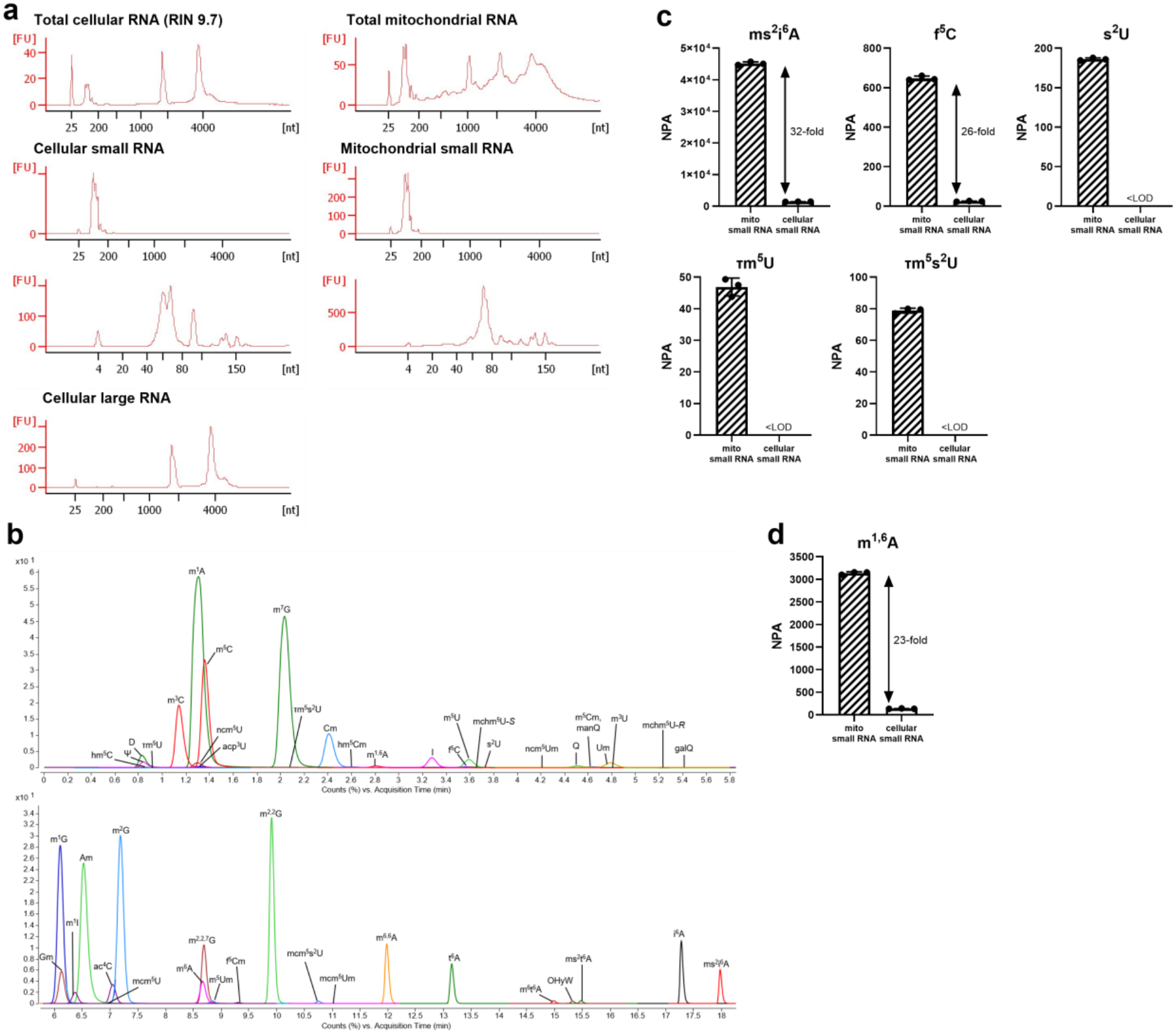
Quality of the RNA preparations, chromatographic separation of the 48 modified ribonucleosides and enrichment of mitochondrial RNA. **a**, Bioanalyzer electropherograms of total cellular RNA, total mitochondrial RNA, cellular small and large RNA, and mitochondrial small RNA fractions used in this study. The small RNA fractions were analyzed with both the RNA 6000 Pico assay (top) and the Small RNA assay (bottom). **b**, Overlaid extracted ion chromatograms of the 48 modified ribonucleosides analyzed in this study, shown in two retention time windows (0–5.8 min and 6–18 min). Each modification is shown from the RNA preparation in which it was most abundant (cellular small RNA, cellular large RNA or mitochondrial small RNA), hydrolyzed with the OPT protocol. **c**, NPA of the mitochondrial tRNA-specific modifications ms^2^i^6^A, f^5^C, s^2^U, τm^5^U, and τm^5^s^2^U in mitochondrial and cellular small RNA hydrolysed with the Brown protocol. Fold enrichment is indicated. <LOD, below the limit of detection. **d**, NPA of m^1,6^A in mitochondrial and cellular small RNA, showing 23-fold enrichment in the mitochondrial fraction. In **c** and **d**, data are mean ± s.d. of three independent hydrolysis reactions; points show individual values.

**Extended Data Fig. 2.**
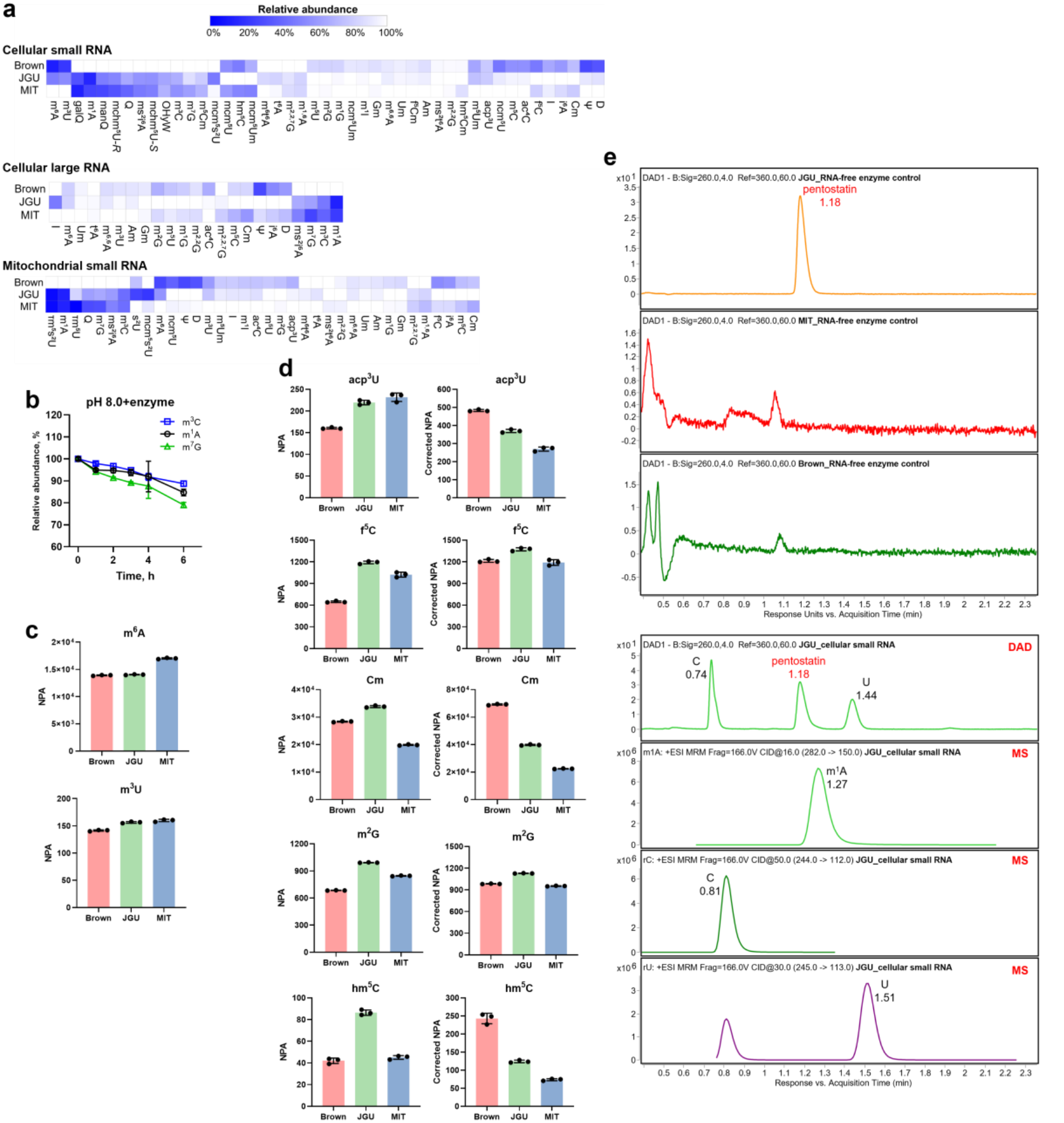
Protocol-dependent differences across RNA preparations, modification stability in the presence of enzymes, matrix correction, and interference from pentostatin. **a**, Relative abundance of each modification in cellular small RNA, cellular large RNA, and mitochondrial small RNA hydrolyzed with the Brown, JGU and MIT protocols, normalized to the protocol yielding the highest mean NPA (100%). Only modifications detected in the respective preparation are shown. **b**, Stability of m^3^C, m^1^A, and m^7^G during incubation in MIT buffer (pH 8.0) at 37 °C in the presence of enzymes, shown as the percentage remaining relative to 0 h. **c**, NPA of m^6^A and m^3^U in cellular large RNA hydrolysates obtained with the three protocols. **d**, NPA (left) and matrix-corrected NPA (right) of acp^3^U and f^5^C in mitochondrial small RNA, m^2^G and Cm in cellular large RNA, and hm^5^C in cellular small RNA hydrolysates. Corrected NPA = NPA/(1 + ME/100), where ME is the matrix effect (%) of the corresponding enzyme-free reaction buffer (Fig. 2f and Online Methods). **e**, Interference from pentostatin in JGU hydrolysates. Top: DAD chromatograms (260 nm) of RNA-free enzyme controls for the JGU, MIT and Brown protocols; pentostatin elutes at 1.18 min in the JGU control only. Bottom: DAD chromatogram of a JGU hydrolysate of cellular small RNA, with multiple reaction monitoring (MRM) chromatograms of m^1^A (*m/z* 282 → 150), C (*m/z* 244 → 112) and U (*m/z* 245 → 113). Retention times in the MRM traces are ∼0.07 min later than those in the DAD trace due to the transit time between DAD and MS, so pentostatin and m^1^A enter the ion source simultaneously. In **b–d**, data are mean ± s.d. of three independent reactions; points show individual values.

**Extended Data Fig. 3.**
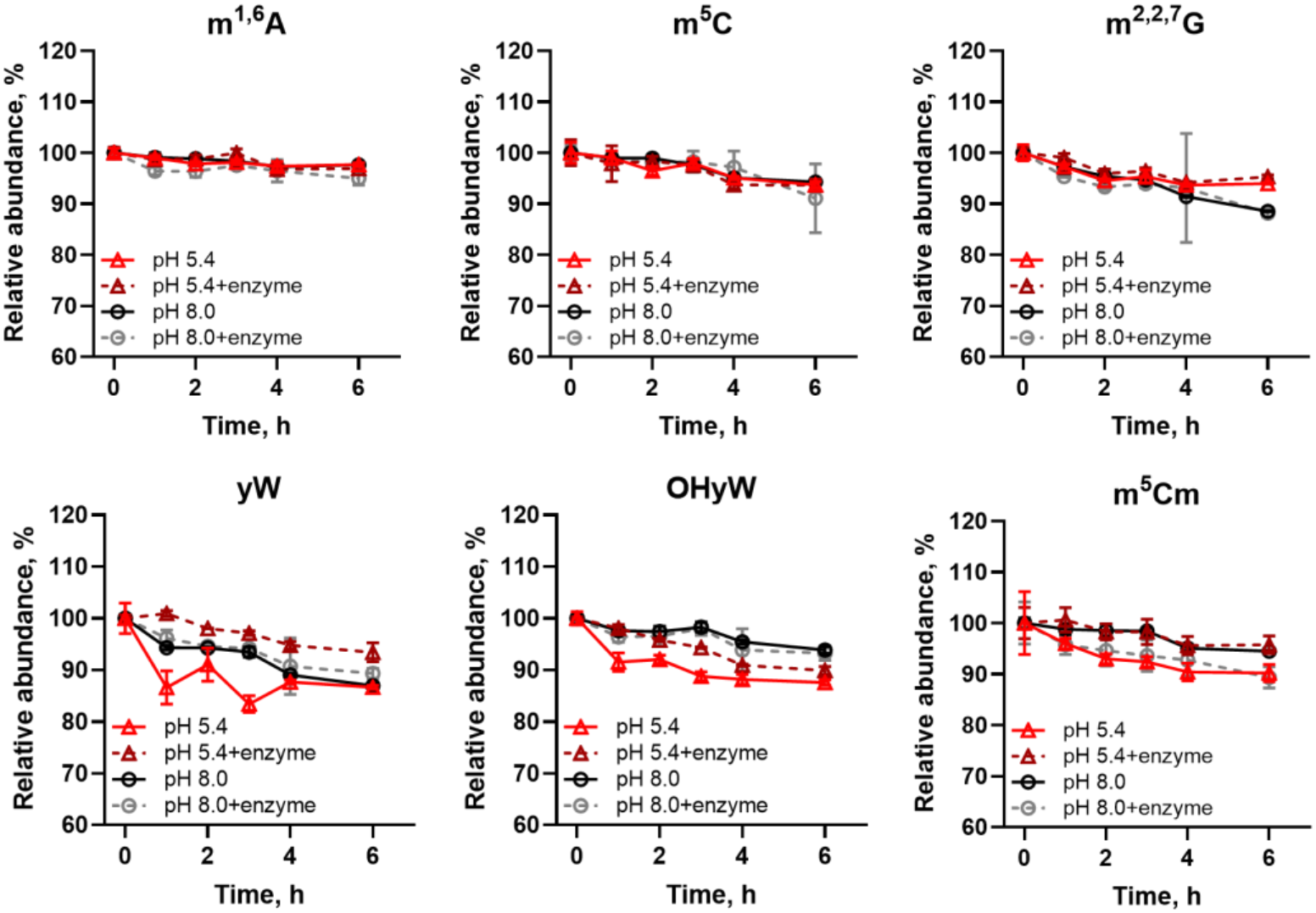
Stability of additional modified ribonucleosides at pH 5.4 and pH 8.0. Relative abundance of m^1,6^A, m^5^C, m^2,2,7^G, yW, OHyW, and m^5^Cm during incubation at 37 °C in OPT (pH 5.4) and MIT (pH 8.0) buffers with or without enzymes. Values are expressed relative to 0 h of the same condition. Data are mean ± s.d. of three technical injections of a single incubation.

**Extended Data Fig. 4.**
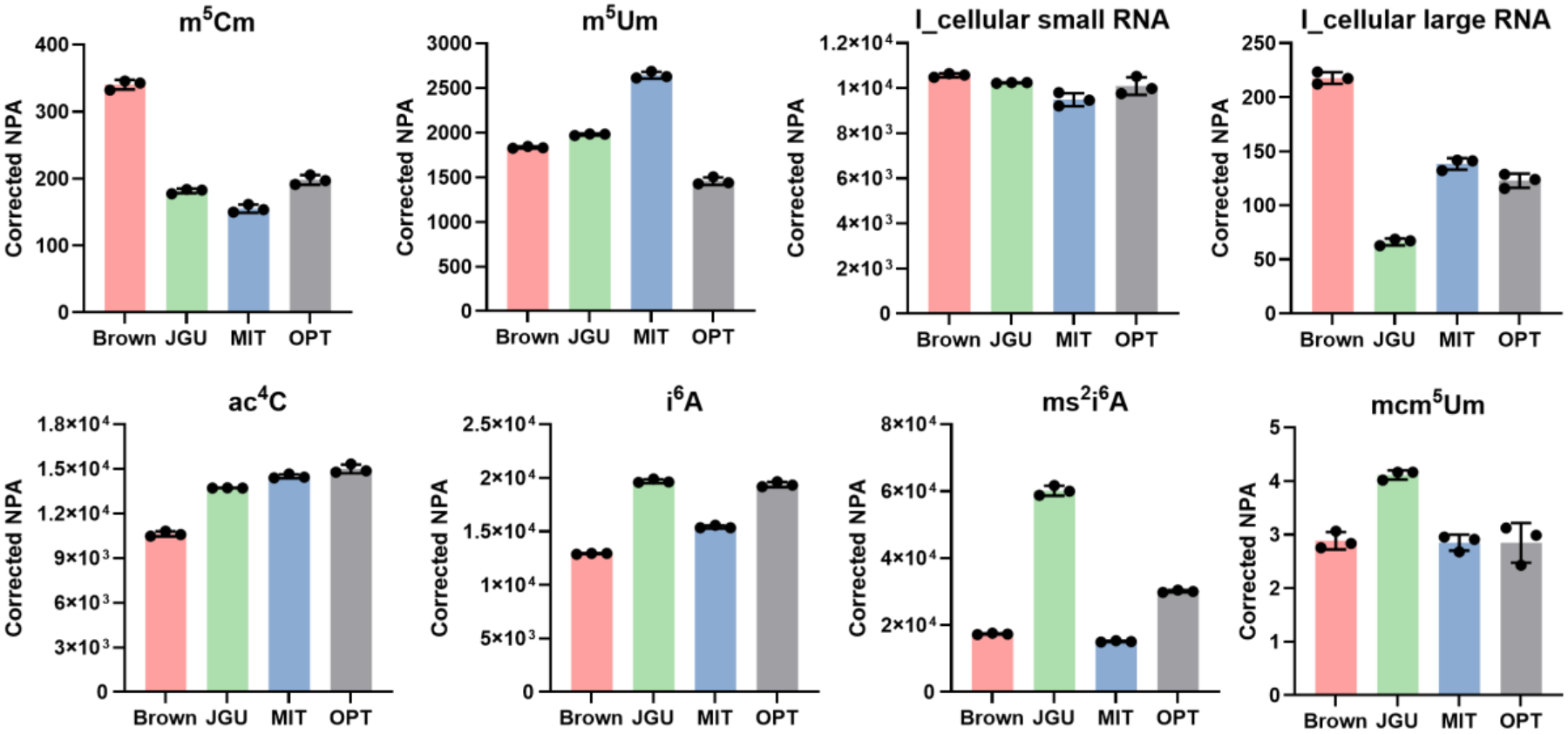
Modifications with protocol-dependent differences not assigned to a mechanistic group. Matrix-corrected NPA of m5Cm, m5Um, I, ac4C, i6A, and mcm5Um in cellular small RNA, I in cellular large RNA, and ms2i6A in mitochondrial small RNA following hydrolysis using the Brown, JGU, MIT, and OPT protocols. Matrix-corrected NPA = NPA/(1 + ME/100), where ME is the matrix effect (%) of the corresponding enzyme-free reaction buffer (Fig. 2f and Online Methods). Data are mean ± s.d. of three independent hydrolysis reactions; points show individual values.

**Extended Data Fig. 5.**
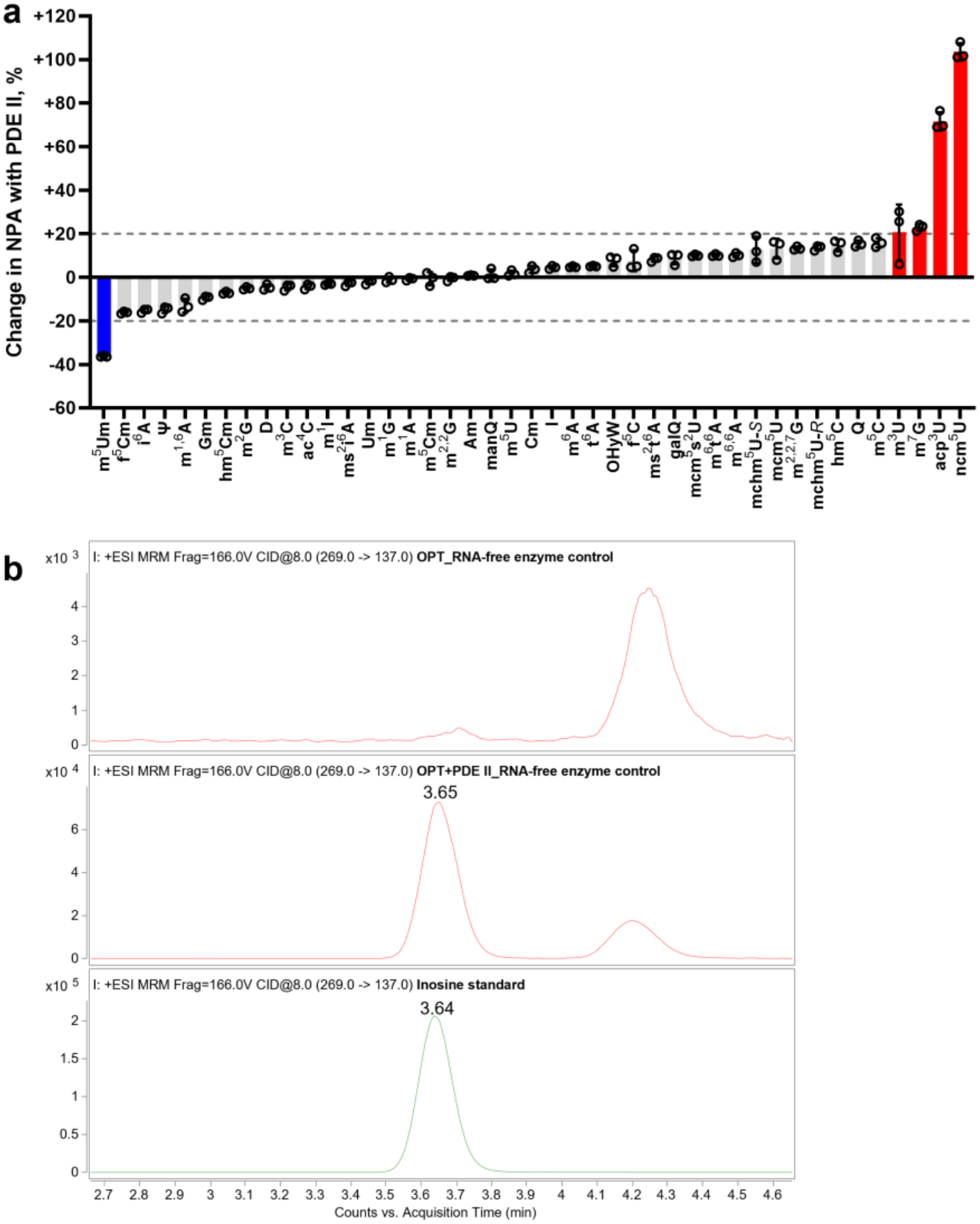
Effect of supplementing the OPT protocol with phosphodiesterase II. **a**, Change in NPA when PDE II was added to the OPT protocol, for 43 modifications in cellular small RNA, relative to the OPT protocol alone. Dashed lines indicate ±20%, the coefficient of variation for relative quantification in the previous multi-laboratory study. Red and blue bars indicate modifications increased or decreased, respectively, by more than 20%. Data are mean ± s.d. of three independent hydrolysis reactions; points show individual reactions, each relative to the mean without PDE II. **b**, Extracted ion chromatograms (*m/z* 269 → 137) of RNA-free enzyme controls of the OPT protocol without (top) and with (middle) PDE II, and of the synthetic standard of I (bottom). The peak at 3.65 min in the PDE II-containing control co-elutes with I, indicating contamination of I introduced by PDE II. The peak at ∼4.2 min in both controls is consistent with the M+1 isotopologue of adenosine.

## Notes

### Competing Interest Statement

The authors have declared no competing interest.

## References

1 Roundtree, I. A., Evans, M. E., Pan, T. & He, C. Dynamic RNA Modifications in Gene Expression Regulation. Cell 169, 1187–1200 (2017). 10.1016/j.cell.2017.05.045

2 Frye, M., Harada, B. T., Behm, M. & He, C. RNA modifications modulate gene expression during development. Science 361, 1346–1349 (2018). 10.1126/science.aau1646

3 Sordyl, D. et al. MODOMICS: a database of RNA modifications and related information. 2025 update and 20th anniversary. Nucleic Acids Res 54, D219–D225 (2026). 10.1093/nar/gkaf1284

4 Chan, C.-K., Reading, A., Begley, T. & Dedon, P. The Expanding Chemical Alphabet of the Human RNome. Preprints (2026). 10.20944/preprints202607.2379.v1

5 Dedon, P. C. & Begley, T. J. A system of RNA modifications and biased codon use controls cellular stress response at the level of translation. Chem Res Toxicol 27, 330–337 (2014). 10.1021/tx400438d

6 Reading, A. et al. Stress-Induced Reprogramming of tRNA Epitranscriptome in the Industrially Important Yeast Komagataella phaffii. Chemical Research in Toxicology 39, 2137–2149 (2026). 10.1021/acs.chemrestox.6c00393

7 McShane, A. E. et al. Enterohemorrhagic Escherichia coli O157:H7 responds to norepinephrine gradients by tRNA reprogramming and codon-biased translation of virulence genes. mSystems 11, e0141825 (2026). 10.1128/msystems.01418-25

8 Shi, H., Wei, J. & He, C. Where, When, and How: Context-Dependent Functions of RNA Methylation Writers, Readers, and Erasers. Mol Cell 74, 640–650 (2019). 10.1016/j.molcel.2019.04.025

9 Dedon, P. C. & Begley, T. J. Dysfunctional tRNA reprogramming and codon-biased translation in cancer. Trends Mol Med 28, 964–978 (2022). 10.1016/j.molmed.2022.09.007

10 Suzuki, T. The expanding world of tRNA modifications and their disease relevance. Nat Rev Mol Cell Biol 22, 375–392 (2021). 10.1038/s41580-021-00342-0

11 Jonkhout, N. et al. The RNA modification landscape in human disease. RNA 23, 1754–1769 (2017). 10.1261/rna.063503.117

12 Pardi, N., Hogan, M. J., Porter, F. W. & Weissman, D. mRNA vaccines - a new era in vaccinology. Nat Rev Drug Discov 17, 261–279 (2018). 10.1038/nrd.2017.243

13 Andries, O. et al. N(1)-methylpseudouridine-incorporated mRNA outperforms pseudouridine-incorporated mRNA by providing enhanced protein expression and reduced immunogenicity in mammalian cell lines and mice. J Control Release 217, 337–344 (2015). 10.1016/j.jconrel.2015.08.051

14 Nance, K. D. & Meier, J. L. Modifications in an Emergency: The Role of N1-Methylpseudouridine in COVID-19 Vaccines. ACS Cent Sci 7, 748–756 (2021). 10.1021/acscentsci.1c00197

15 Herbert, C., Valesyan, S., Kist, J. & Limbach, P. A. Analysis of RNA and Its Modifications. Annu Rev Anal Chem (Palo Alto Calif) 17, 47–68 (2024). 10.1146/annurev-anchem-061622-125954

16 Su, D. et al. Quantitative analysis of ribonucleoside modifications in tRNA by HPLC-coupled mass spectrometry. Nat Protoc 9, 828–841 (2014). 10.1038/nprot.2014.047

17 Xie, Y. et al. Permethylation of Ribonucleosides Provides Enhanced Mass Spectrometry Quantification of Post-Transcriptional RNA Modifications. Anal Chem 94, 7246–7254 (2022). 10.1021/acs.analchem.2c00471

18 Hengesbach, M. et al. Toward standardized epitranscriptome analytics: an inter-laboratory comparison of mass spectrometric detection and quantification of modified ribonucleosides in human RNA. Nucleic Acids Res 53 (2025). 10.1093/nar/gkaf895

19 Ammann, G., Berg, M., Dalwigk, J. F. & Kaiser, S. M. Pitfalls in RNA Modification Quantification Using Nucleoside Mass Spectrometry. Acc Chem Res 56, 3121–3131 (2023). 10.1021/acs.accounts.3c00402

20 Kaiser, S. et al. Strategies to Avoid Artifacts in Mass Spectrometry-Based Epitranscriptome Analyses. Angew Chem Int Ed Engl 60, 23885–23893 (2021). 10.1002/anie.202106215

21 Consortium, I. H. R. P. Unlocking the regulatory code of RNA: launching the Human RNome Project. Genome Biol 26, 367 (2025). 10.1186/s13059-025-03824-y

22 Suzuki, T., Suzuki, T., Wada, T., Saigo, K. & Watanabe, K. Taurine as a constituent of mitochondrial tRNAs: new insights into the functions of taurine and human mitochondrial diseases. EMBO J 21, 6581–6589 (2002). 10.1093/emboj/cdf656

23 You, X. J. et al. Formation and removal of 1,N6-dimethyladenosine in mammalian transfer RNA. Nucleic Acids Res 50, 9858–9872 (2022). 10.1093/nar/gkac770

24 Macon, J. B. & Wolfenden, R. 1-Methyladenosine. Dimroth rearrangement and reversible reduction. Biochemistry 7, 3453–3458 (1968). 10.1021/bi00850a021

25 Karp, N. A. et al. Addressing accuracy and precision issues in iTRAQ quantitation. Mol Cell Proteomics 9, 1885–1897 (2010). 10.1074/mcp.M900628-MCP200

26 Chetsanga, C. J. & Makaroff, C. Alkaline opening of imidazole ring of 7-methylguanosine. 2. Further studies on reaction mechanisms and products. Chem Biol Interact 41, 235–249 (1982). 10.1016/0009-2797(82)90092-8

27 Behm-Ansmant, I., Helm, M. & Motorin, Y. Use of specific chemical reagents for detection of modified nucleotides in RNA. J Nucleic Acids 2011, 408053 (2011). 10.4061/2011/408053

28 Wu, J. et al. Ion-Pair-Free Capillary HILIC-MS for Sensitive Nucleic Acid Analysis and RNA Modification Mapping. bioRxiv, 2026.2008.2019.745671 (2026). 10.64898/2026.08.19.745671

29 Sochacka, E., Bartos, P., Kraszewska, K. & Nawrot, B. Desulfuration of 2-thiouridine with hydrogen peroxide in the physiological pH range 6.6-7.6 is pH-dependent and results in two distinct products. Bioorg Med Chem Lett 23, 5803–5805 (2013). 10.1016/j.bmcl.2013.08.114

30 Kutryb-Zajac, B., Mierzejewska, P., Slominska, E. M. & Smolenski, R. T. Therapeutic Perspectives of Adenosine Deaminase Inhibition in Cardiovascular Diseases. Molecules 25 (2020). 10.3390/molecules25204652

31 Kang, B. I. et al. Identification of 2-methylthio cyclic N6-threonylcarbamoyladenosine (ms2ct6A) as a novel RNA modification at position 37 of tRNAs. Nucleic Acids Res 45, 2124–2136 (2017). 10.1093/nar/gkw1120

32 Mo, Y. et al. Translational regulation by oxidative desulfuration of tRNA modifications. Nat Commun 17 (2026). 10.1038/s41467-026-70126-7

33 Sierant, M. et al. Studies on the Oxidative Damage of the Wobble 5-Methylcarboxymethyl-2-Thiouridine in the tRNA of Eukaryotic Cells with Disturbed Homeostasis of the Antioxidant System. Int J Mol Sci 25 (2024). 10.3390/ijms252212336

34 King, R., Bonfiglio, R., Fernandez-Metzler, C., Miller-Stein, C. & Olah, T. Mechanistic investigation of ionization suppression in electrospray ionization. J Am Soc Mass Spectrom 11, 942–950 (2000). 10.1016/S1044-0305(00)00163-X

35 Jora, M. et al. Chemical Amination/Imination of Carbonothiolated Nucleosides During RNA Hydrolysis. Angew Chem Int Ed Engl 60, 3961–3966 (2021). 10.1002/anie.202010793

36 Lange, V., Picotti, P., Domon, B. & Aebersold, R. Selected reaction monitoring for quantitative proteomics: a tutorial. Mol Syst Biol 4, 222 (2008). 10.1038/msb.2008.61

37 Sun, J. et al. tRNA modification profiling reveals epitranscriptome regulatory networks in Pseudomonas aeruginosa. Nucleic Acids Res 53 (2025). 10.1093/nar/gkaf696

38 Bessler, L. et al. Esterification of Cyclic N(6)-Threonylcarbamoyladenosine During RNA Sample Preparation. ChemMedChem 19, e202400115 (2024). 10.1002/cmdc.202400115

39 Matuszewski, M. et al. A hydantoin isoform of cyclic N6-threonylcarbamoyladenosine (ct6A) is present in tRNAs. Nucleic Acids Res 45, 2137–2149 (2017). 10.1093/nar/gkw1189

40 Miyauchi, K., Kimura, S. & Suzuki, T. A cyclic form of N6-threonylcarbamoyladenosine as a widely distributed tRNA hypermodification. Nat Chem Biol 9, 105–111 (2013). 10.1038/nchembio.1137

